# Accelerating training and inference across AlphaFold3-style models via kernel and pipeline optimization

**DOI:** 10.64898/2026.12.04.771412

**Authors:** Sanggeun Park, Minkyung Baek

**Affiliations:** Department of Biological Sciences, Seoul National University, Seoul, Republic of Korea; Artificial Intelligence Institute, Seoul National University, Seoul, Republic of Korea; Interdisciplinary Program in Artificial Intelligence, Seoul National University, Republic of Korea

## Abstract

The computational cost of biomolecular structure prediction limits the use of complementary predictors and repeated testing of model modifications. Here we introduce FoldJet Engine, a reusable library of custom forward and backward CUDA kernels tuned for four NVIDIA GPU architectures, together with FoldJet, a PyTorch framework pairing these kernels with pipeline optimizations across 11 AlphaFold3-style models. On an NVIDIA H100, median inference speed-ups across models ranged from 3.9× to 6.6× over compiled PyTorch and from 1.5× to 5.2× over Anthropic’s inference kits, while AlphaFold3 training accelerated 3.1× over compiled cuEquivariance. Predictions using the default bf16 precision remained close to those from PyTorch. In Protenix v1 fine-tuning, FoldJet maintained similar losses over matched training steps while completing more than three times as many parameter updates within a comparable time budget. These gains make it more practical to evaluate larger pools of candidate structures and compare model modifications or training settings within a fixed GPU budget.

## Main

AlphaFold3^1^ and related open models^2–10^ predict biomolecular complexes through a shared architectural framework that combines a Pairformer trunk with diffusion-based coordinate generation. Applying complementary predictors to the same target provides a broader pool of candidate structures^11^, while access to trainable models allows researchers to test methodological changes and adapt predictors to specific applications^2,3^. The computational cost of running and updating these models limits how extensively such approaches can be explored. Because many of their most expensive operations are shared, optimizing these operations can reduce the cost of inference and training across models.^1–10^ NVIDIA cuEquivariance^12^ and Anthropic’s FlashPairformer kernels and model-specific inference kits^13^ reduce parts of this cost, but coverage varies across model variants, backward passes and GPU generations. In parallel, unified multi-model efforts such as af3-any-model (now colabfold-jax)^14^ bring multiple AlphaFold3-style models together on a JAX frontend with custom kernels. Here we introduce FoldJet, which brings 11 AlphaFold3-style models into a single PyTorch codebase powered by our kernel library, FoldJet Engine, to accelerate both inference and training (**Fig. 1a**). We developed the kernels in a profile-guided loop with coding agents, using numerical checks and GPU timing measurements to guide revisions (**Supplementary Fig. 1**). FoldJet Engine provides forward and backward passes for the 22 operation types represented across these models, with kernels tuned for the NVIDIA A100, H100, B200 and RTX 5090 (**Supplementary Fig. 2**).

**Figure 1.**
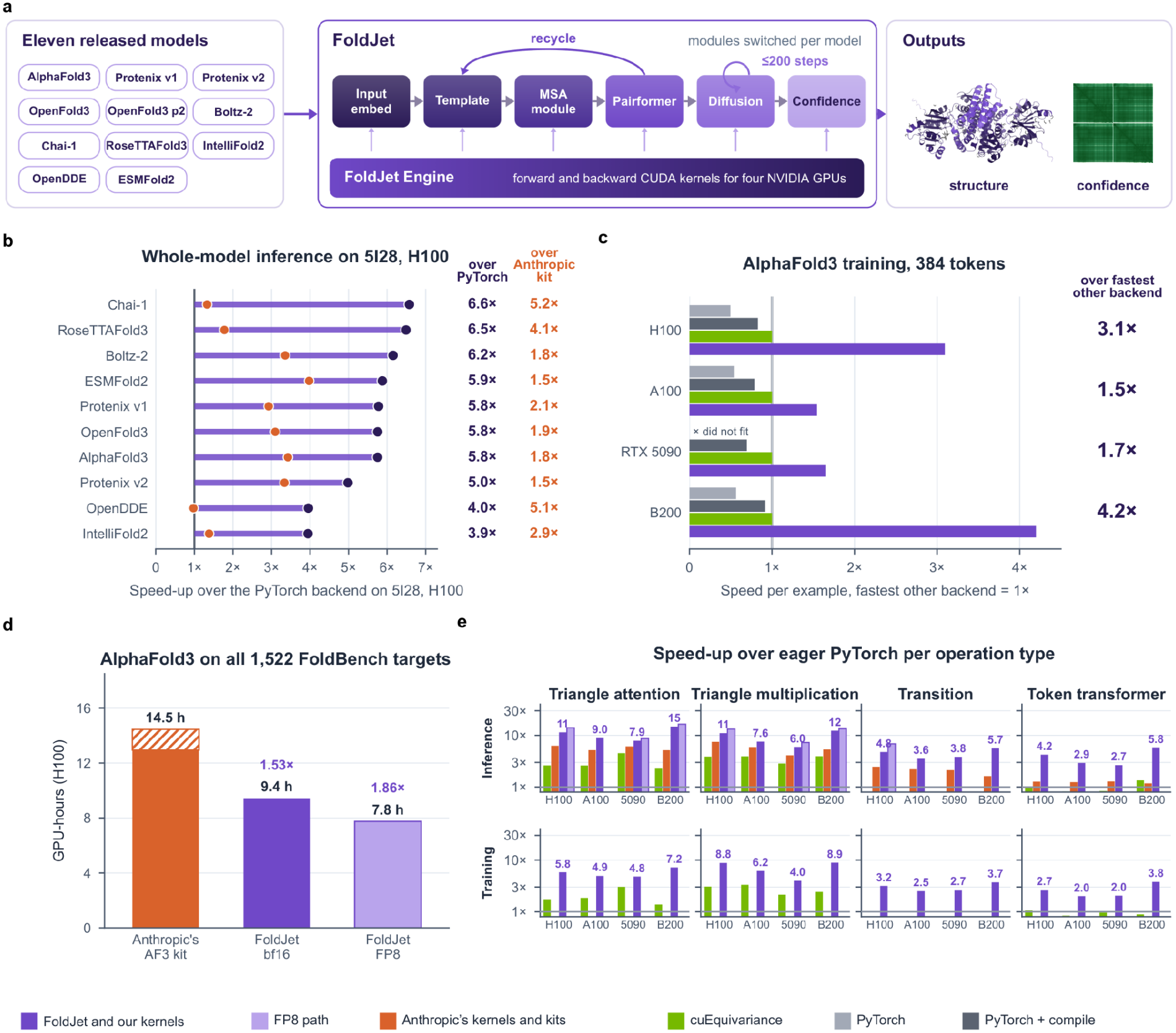
FoldJet accelerates inference and training through shared optimized kernels. **a**, FoldJet integrates 11 released structure predictors into one codebase, supported by FoldJet Engine. Model-specific modules use optimized forward and backward kernels available for four NVIDIA GPU architectures. **b**, FoldJet accelerates whole-model inference across predictors on an H100. FoldJet and its PyTorch backend use identical torch.compile^15^ and CUDA graph^20^ settings. Purple and orange points show FoldJet and the Anthropic kit in its fast mode, respectively, relative to each model’s PyTorch backend (1×). Values are medians over input sizes completed by all three implementations; the two columns report FoldJet’s speed-ups over each comparator. For IntelliFold2, the kit is our adaptation of the AlphaFold3 JAX kit. OpenFold3 preview 2 shares FoldJet runtimes with OpenFold3 and is omitted here (Supplementary Table 1). **c**, FoldJet Engine accelerates AlphaFold3 training across all four GPUs. Each example uses 384 tokens and 48 diffusion augmentations. Speeds are normalized to the fastest alternative backend on each GPU (1×), with FoldJet Engine’s speed-ups labeled. The cross indicates that PyTorch without compilation exceeded RTX 5090 memory capacity. **d**, FoldJet reduces total GPU time for large-scale AlphaFold3 inference. Bars show H100 GPU-hours for all 1,522 FoldBench targets with 25 samples per target, including model loading and compilation. Hatching indicates the Anthropic kit’s memory-saving mode. Labels above the FoldJet bars report speed-ups relative to the kit. **e**, Shared operations are accelerated in both inference and training. Speed-ups over PyTorch without compilation are shown on logarithmic axes for four operation types. Upper and lower rows show inference and training, respectively, with training including the backward pass. Labels report FoldJet Engine’s CUDA-kernel speed-ups. FP8 bars are shown where supported; missing bars indicate unsupported operations. Benchmark protocols are provided in Methods.

Across models, FoldJet achieved median full-model inference speed-ups of 3.9× to 6.6× over compiled PyTorch^15^ and 1.5× to 5.2× over the Anthropic kit on an H100 (**Fig. 1b**). We benchmarked input lengths from 128 to 2,048 tokens, calculating each model’s median over the lengths that all three implementations completed. For the PyTorch comparison, both backends ran the same model code with identical settings, isolating the effect of replacing the kernels, whereas the Anthropic kits were run as released in their own software environments. FoldJet was faster than the kit at every input length that both completed on the H100, and this advantage held across completed comparisons on the other GPUs (**Supplementary Figs. 3**,**4**). Detailed timings, memory limits and execution settings by model, input length and GPU are reported in **Supplementary Note 1**.

FoldJet also accelerated training, including the backward pass that computes gradients for updating model parameters. On an H100, FoldJet processed an AlphaFold3 training example in 0.81 s and a Protenix v1 example in 0.79 s, using a crop size of 384 tokens with 48 diffusion augmentations. These times corresponded to speed-ups of 3.1× and 2.9×, respectively, over compiled cuEquivariance, the fastest alternative tested (**Fig. 1c, Supplementary Note 1**), aided by FoldJet’s lower memory footprint, which fit all 48 augmentations in a single pass rather than two batches of 24. The gains also enabled a consumer GPU to outperform the tested alternatives on data-center GPUs for the same workload. With FoldJet Engine, an RTX 5090 processed the AlphaFold3 training workload in 1.76 s per example, compared with 2.5 s for the fastest alternative on an H100 and 5.1 s on an A100 (**Supplementary Fig. 7b**).

Large-scale prediction workloads, such as evaluating protein design candidates or modeling structures across a proteome, require efficient processing of many molecular inputs. To assess performance in this setting, we used all 1,522 FoldBench^16^ targets as an end-to-end inference workload, running AlphaFold3 with identical model weights and 25 samples per target in both implementations. FoldJet reduced total H100 GPU time from 14.5 GPU-hours with the Anthropic kit to 9.4 GPU-hours in bf16, a 35% reduction (**Fig. 1d**). These totals include model loading, compilation and concurrent scheduling of up to three small targets per GPU. An optional FP8 inference path reduced the total to 7.8 GPU-hours (**Supplementary Note 1**).

To investigate the sources of the speed-ups, we profiled the triangle operations shared across models and found that separate kernels in PyTorch without compilation repeatedly wrote intermediate results to GPU memory and read them back. At 1,024 tokens, a single triangle-attention operation generated a total of 131 GB of reads and writes to H100 GPU memory. FoldJet fused operations around matrix products to keep intermediate results in faster on-chip storage^17^, reducing this traffic 45-fold, to 2.94 GB (**Supplementary Table 5**). For backward passes, the kernels retain compact state and recompute projections and attention probabilities when needed to calculate gradients, rather than storing these larger intermediates. The optimized kernels accelerated shared operations in both inference and training. For example, on the H100, triangle multiplication was 11.1× faster in inference and 8.8× faster in training, including the backward pass, than PyTorch without compilation (**Fig. 1e**). **Supplementary Note 2** reports results by operation type, input size and GPU architecture, including comparisons with other optimized kernels where supported. Pipeline optimizations further reduced the full FoldBench run from 11.7 to 9.4 GPU-hours (Supplementary Note 1 and Supplementary Fig. 9).

FoldJet predictions generally remained close to those from PyTorch across all 11 supported models. We selected 27 FoldBench targets, comprising one short, one medium-length and one long target from each of nine categories. Each FoldJet–PyTorch comparison used identical model inputs, including the initial diffusion noise. Median Cα or C1′ RMSD between FoldJet and PyTorch predictions was 0.34 Å in bf16 and 0.49 Å in FP8. By comparison, changing only the random diffusion noise in PyTorch produced a median RMSD of 1.47 Å (**Fig. 2a**).

**Figure 2.**
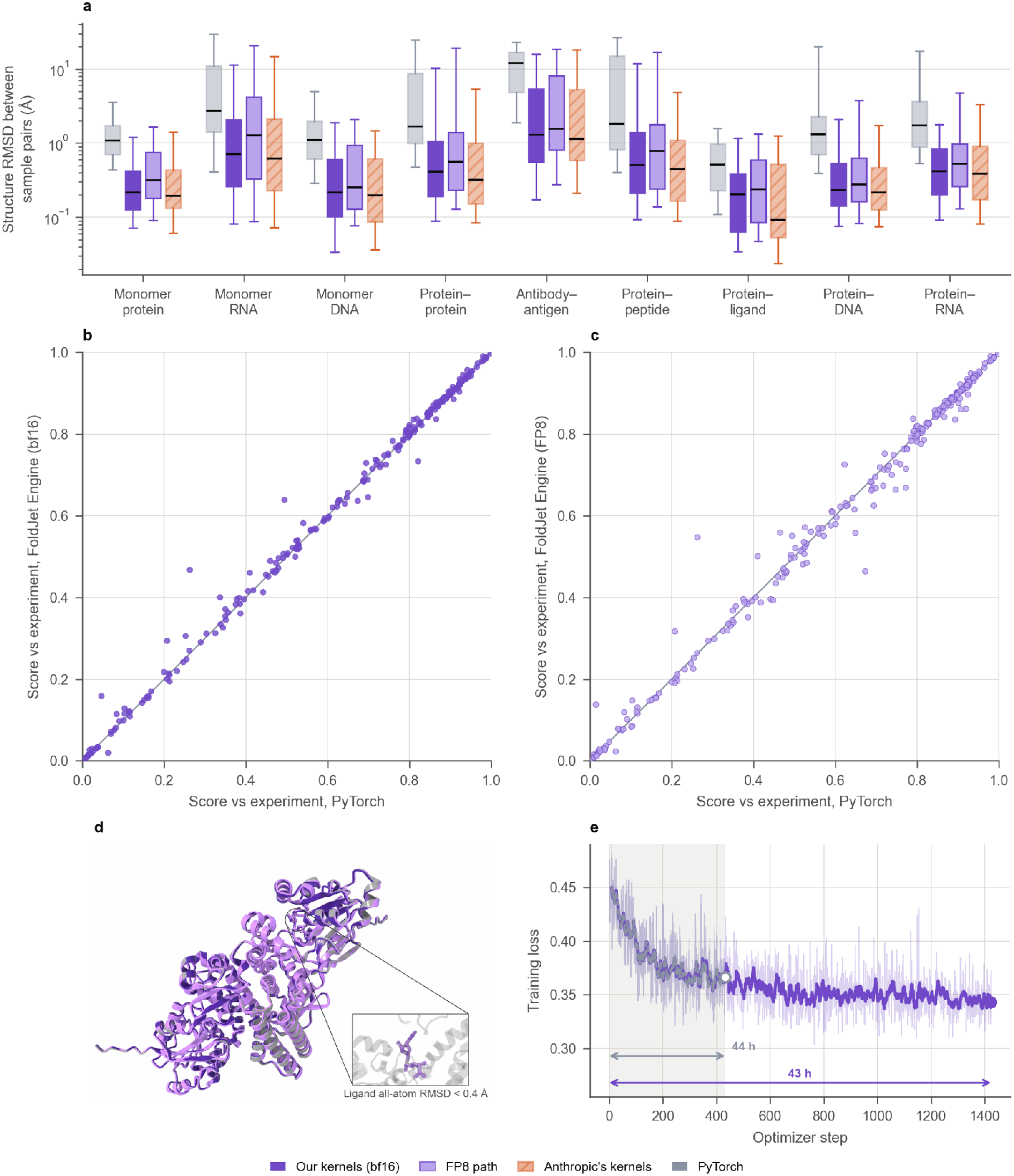
Agreement with PyTorch in structure prediction and training. **a**, Structural differences introduced by replacing kernels are generally smaller than differences between PyTorch predictions generated with different random diffusion noise. Boxes show Cα or C1′ RMSD for nine FoldBench categories on a logarithmic scale. Comparisons with FoldJet Engine in bf16, its FP8 path and Anthropic’s kernels use identical model inputs, including the initial diffusion noise, for each prediction pair. Grey boxes compare PyTorch predictions generated with different random diffusion noise for the same input. Boxes span the interquartile range, central lines mark medians and whiskers indicate the 5th and 95th percentiles. **b**,**c**, Prediction scores against experimental structures broadly agree with those from PyTorch, with larger deviations in FP8. Scores with FoldJet Engine in bf16 (b) and FP8 (c) are plotted against PyTorch scores. Each point represents a score averaged over five predictions; diagonal lines indicate equality. **d**, The FinI complex illustrates agreement in both protein and bound-ligand coordinates. AlphaFold3 predictions for the dimeric Diels–Alderase bound to two S-adenosylmethionine molecules (PDB ID: 7WVS) used identical inputs and random seeds with PyTorch, FoldJet Engine in bf16 and FP8. Structures are superposed on Cα atoms, with Cα RMSD of at most 0.251 Å and RMSD below 0.4 Å for each ligand relative to PyTorch. The inset shows the ligand overlay. **e**, FoldJet maintains similar training losses over matched steps while completing more updates within a comparable time budget. Protenix v1 was fine-tuned with FoldJet and compiled PyTorch on two H100 GPUs per run, starting from the same checkpoint and using the same data order and random seed. Thin traces show per-step losses and thick traces show trailing means over 10 steps. Shading marks steps completed by both runs; arrows indicate elapsed training time. Benchmark protocols are provided in Methods.

We also assessed prediction accuracy against experimental structures using monomer lDDT^18^, interface DockQ^19^ and ligand lDDT-PLI, averaging each score over five samples. Scores generally tracked those from PyTorch, with larger deviations in FP8 than in bf16 (**Fig. 2b,c**). In bf16, the average change was below 0.01 for each metric. The FinI complex illustrates the close agreement in both protein and bound-ligand coordinates (**Fig. 2d**). FP8 also showed some loss of accuracy, reducing mean monomer lDDT by 0.011 (**Supplementary Note 3**). A separate AlphaFold3 evaluation on the full FoldBench confirmed an accuracy loss on RNA monomers: across 15 targets, mean lDDT over 25 samples per target was 0.014 lower with FP8 than with FoldJet’s PyTorch backend (1.4 points on the 0–100 scale in Supplementary Table 12). We therefore retain bf16 as the default (**Supplementary Note 3** and **Supplementary Tables 11–12**).

FoldJet also maintained similar training losses while completing more updates within a comparable time budget. We fine-tuned Protenix v1 with FoldJet and compiled PyTorch on two H100 GPUs per run. Both runs started from the same released checkpoint and used the same data order and random seed. Over the 433 shared steps, mean total loss differed by 0.01%, and stepwise total losses had a Pearson correlation of 0.98 (**Fig. 2e**). FoldJet reduced optimizer-step time from 369 s to 108 s, completing 1,424 parameter updates in 43 h compared with 433 updates in 44 h for compiled PyTorch.

The time saved in training can be used to compare training settings, repeat runs across seeds or test which model changes account for an improvement, even in academic laboratories with limited GPU resources. Faster inference similarly makes it more practical to explore candidate structures from complementary predictors or evaluate larger sets of protein designs within a fixed GPU budget. These opportunities are available through FoldJet’s integrated predictors and through FoldJet Engine, which is distributed separately for use in other model implementations. Together, they reduce the computational demands of using existing predictors and developing new variants without requiring changes to the underlying model architectures.

## Methods

### Hardware and software

Experiments were performed on four NVIDIA GPUs: an H100 with 80 GB of HBM3 memory, an A100 PCIe with 80 GB, a B200 with 180 GB and a GeForce RTX 5090 with 32 GB. FoldJet and its PyTorch backend used PyTorch 2.13.0 with CUDA 12.9. Performance comparisons included NVIDIA cuEquivariance 0.12.0^12^ and Anthropic’s kernels and kits^13^. The Anthropic kits were executed in their respective release environments. For IntelliFold2, the AlphaFold3 JAX kit was adapted to incorporate IntelliFold2’s model modifications and weights. Twelve additional public implementations of Pairformer operations were benchmarked without modification, including DeepSpeed4Science EvoformerAttention^21^, MegaFold kernels^22^ and NVIDIA BioNeMo Inference Runtime^23^. The complete set of third-party implementations is listed in **Supplementary Table 6**.

### Model integration

FoldJet represents the 11 AlphaFold3-family predictors as a single PyTorch model graph parameterized by per-model specification rows (DenseSpec) rather than separate codebases. The multi-model integration builds on af3-any-model (originally the af3-any-model branch of sokrypton/alphafold3, now sokrypton/colabfold-jax; Apache-2.0), including its unified single-graph and per-model-convention design, convention naming, the module-level reference oracle used during initial porting, and its reverse-engineered reconstruction of Chai-1 from TorchScript archives. During development and benchmarking, released vendor checkpoints were mapped to the shared AlphaFold3-compatible parameter layout using af3-any-model’s converters. FoldJet now includes self-contained PyTorch/ NumPy converters that reproduce the same parameter layout and naming without JAX or Haiku dependencies. All integrated models were implemented in PyTorch on top of FoldJet Engine and validated against their respective official release implementations across protein, ligand and nucleic acid complexes (Supplementary Note 3 and Supplementary Table 7)

### Kernel development

FoldJet Engine provides prebuilt CUDA kernels for each GPU. Kernel development followed a feedback loop with Claude Code (Anthropic; Opus 5.5, Sonnet 5.5 and Fable 5 at medium to high effort) and Codex (OpenAI; GPT-6-astra and GPT-6.1-sol at low to extra-high effort; **Supplementary Fig. 1**). The authors specified development objectives and testing criteria, and the agents generated kernel implementations, tests and benchmarking code. The agents profiled failed cases using Nsight Compute^24^, and the authors used the resulting reports to determine subsequent revisions. The development history is available in the public code repository, and profiling reports are archived with the data. GPU-specific designs and development criteria are described in **Supplementary Note 2**.

Validation addressed operation support, numerical accuracy and execution speed. During kernel testing, unsupported cases raised an error and were recorded without fallback to another backend. Each output tensor and, for training, each input and parameter gradient was compared with the corresponding float64 PyTorch result using identical inputs. Error definitions and numerical thresholds are given in **Supplementary Note 3** and **Supplementary Table 8**. Integrated models were also compared with their released implementations (**Supplementary Note 3** and **Supplementary Table 7**). Model-level effects of kernel substitution were assessed through the structure and loss comparisons described below in “Prediction fidelity and accuracy” and “Fine-tuning comparison” sections.

### Pipeline optimization

Beyond its kernels, FoldJet runs large sets of predictions with four pipeline optimizations. It runs targets grouped by size, from the largest to the smallest, so that the compiled code and CUDA graphs captured for one size range are reused by the following targets instead of being captured again. For targets of at most 512 tokens, it runs the diffusion of all seeds of a target as one batch and runs up to three such targets concurrently on one GPU with NVIDIA Multi-Process Service. It also overlaps output processing on the CPU, such as writing structures and ranking samples, with computation on the GPU. To measure what each optimization contributes, the bf16 FoldBench run was repeated with all four switched off and then switched on one at a time (Supplementary Note 1 and Supplementary Fig. 9).

### Operation benchmarks

For each benchmark case, all backends processed identical inputs and parameters. Parameters were initialized using fixed random seeds. Executions were conducted under CUDA graphs, with L2 cache flushes performed prior to each run. Following five warmup iterations, 20 to 100 iterations were measured to record the median execution time. This procedure was repeated across three independent processes, taking the median of the three process-level medians. All backends allowed TF32 for float32 matrix multiplications, including the eager PyTorch reference. Pairwise speedups were calculated using only cases completed by both backends. We computed the ratio of their median execution times for each case and took the geometric mean of these ratios for each operation type (**Fig. 1e** and **Supplementary Data 3**). Nsight Compute profiles of the triangle operations on the H100 provided HBM traffic metrics and the fraction of achieved tensor-core peak throughput (**Supplementary Fig. 10** and **Supplementary Table 5**).

The optional FP8 path was applied exclusively during inference, with precision configurations tailored to each operation and GPU architecture (**Supplementary Note 1**). Each FP8 data point in Fig. 1e combines two measured speedups: the speedup of the bf16 CUDA kernels relative to eager PyTorch, and the speedup of FP8 relative to the bf16 kernels. The plotted value represents the product of these two ratios. To quantify the additional speedup gained from FP8, we interleaved execution measurements of the FP8 and bf16 implementations within a single process. Benchmark measurements covered sequence lengths from the shortest length supported for FP8 on each GPU up to 2,048 tokens.

### Whole-model inference benchmarks

For **Fig. 1b**, we replicated azurin (PDB entry 5I28) into 1, 2, 4, 8, 12, and 16 identical chains. Its 128-residue chain provided inputs ranging from 128 to 2,048 tokens. Each model was evaluated using the same MSA of 6,790 rows and four templates, with the exception of RoseTTAFold3, which received one template per chain, and ESMFold2, which used no templates. Benchmarks were conducted in bf16 precision with four trunk passes, 200 diffusion steps (134 for ESMFold2, as in its release), and five samples per run.

The Anthropic kit was evaluated in fast mode; configurations exceeding memory boundaries were re-evaluated using memory-saving big mode in a separate process. Runtimes for the kit captured the forward pass, reporting the median latency across five forward passes following two warmup iterations. FoldJet and its PyTorch backend were benchmarked using torch.compile and CUDA graphs, with reported runtimes representing the median of the final five passes across six execution iterations. PyTorch out-of-memory errors were verified in isolated processes. Because FoldJet shares execution logic and settings across OpenFold3 and its preview 2 variant (differing only in model weights), OpenFold3 runtimes also serve as the reference baseline for the preview 2 kit. In **Fig. 1b**, median speedup metrics were computed exclusively over sequence lengths completed by all three implementations. Comprehensive benchmarking data are detailed in **Supplementary Table 1** and **Supplementary Fig. 3**.

For the end-to-end evaluation in **Fig. 1d**, all 1,522 FoldBench targets were evaluated using both the Anthropic kit and FoldJet’s AlphaFold3 implementation. Both setups utilized DeepMind AlphaFold3 weights, five fixed random seeds (42, 66, 101, 2024, and 8888) with five samples per seed, 200 diffusion steps, and 11 trunk passes. Input datasets generated by FoldJet were shared across both backends, including species-tagged MSAs for sequence pairing and up to four templates per protein chain. The Anthropic kit was executed in PyTorch fast mode across two H100 GPUs (761 targets per GPU), re-running failed targets in big mode. FoldJet processed all targets for each precision setting across two H100 GPUs with the pipeline optimizations described above. Total GPU-hours reflect the number of GPUs multiplied by wall-clock time, incorporating model loading, compilation overhead, and failed execution attempts by the kit. Consequently, this benchmark reflects cumulative gains from both kernel optimizations and improved workload scheduling (**Supplementary Note 1**).

### Training throughput benchmarks

We evaluated AlphaFold3 and Protenix v1 training throughput on a single GPU using the FoldJet benchmark, which measures complete optimizer step durations for examples loaded directly into GPU memory, bypassing data loading overhead (**Fig. 1c** and **Supplementary Fig. 7**). The benchmark suite comprised eight FoldBench targets of 268 to 384 tokens, featurized and padded to 384 tokens, 4,096 atoms, 16,384 MSA rows, and four templates. All backends processed identical examples, trunk passes, and random seeds under the Protenix protocol: one to four trunk passes, a bfloat16 trunk, a float32 diffusion head, 48 diffusion augmentations, a 20-step diffusion mini-rollout for confidence losses, and activation checkpointing.

Each gradient-accumulation step was executed within a CUDA graph. PyTorch was benchmarked with and without torch.compile, whereas cuEquivariance was evaluated using torch.compile as its optimal configuration. Each benchmark run comprised six optimizer steps across eight examples, with performance reported as the median over the final five steps. Backends unable to accommodate all 48 augmentations simultaneously processed them in smaller batches. On the H100, FoldJet executed all 48 augmentations concurrently, whereas the cuEquivariance baseline used two batches of 24. On the RTX 5090, all successful backends operated with six batches of eight (**Supplementary Note 1**).

### Prediction fidelity and accuracy

We selected target assemblies at the 10th, 50th, and 90th percentiles of token length across each of the nine FoldBench tasks, yielding 27 targets ranging from 28 to 2,008 tokens (**Supplementary Table 2**). FoldBench inputs included MSAs for each polymer chain and templates for protein chains when available; RoseTTAFold3 was evaluated without templates, consistent with its default release configuration. All 11 models were executed eagerly, without torch.compile or CUDA graphs, using a fixed seed of 0, four trunk passes, 200 diffusion steps (134 for ESMFold2, as in its release), and five samples per target. FoldJet bf16, FP8, and baseline PyTorch runs shared identical model code and inputs, including initial diffusion noise. Paired comparisons evaluated targets successfully completed by both backends (**Supplementary Table 3**), forming the basis for **Fig. 2a–d**.

The Anthropic kits run the original code of each model with its own featurization and random number generator, so their samples cannot be paired with PyTorch samples that start from the same noise. To compare Anthropic’s kernels sample by sample (Fig. 2a), we therefore ran their released kernels inside FoldJet through a FoldJet Engine adapter in a separate run. Model code, inputs, random seeds and initial diffusion noise were those of the PyTorch run, so only the kernels differed. Operations that Anthropic’s kernels do not support ran with PyTorch. This setup was used only for the accuracy comparison and gave 1,155 sample pairs (**Supplementary Note 3**).

For each model and target, the *k*-th prediction from an optimized kernel backend was paired directly with the *k*-th PyTorch prediction derived from matching initial noise. Structural RMSD was computed following Kabsch superposition^25^ using Cα atoms for proteins and C1′ atoms for nucleic acid residues. Baseline sampling variation was quantified by computing RMSD between distinct PyTorch samples of the same target (**Supplementary Table 9**). Additional evaluations detailing pLDDT and PAE metrics are provided in **Supplementary Note 3**.

Predictions were scored against experimental structures using the standard FoldBench evaluation pipeline, relying on OpenStructure^26^ 2.8.0 for lDDT^18^, ligand geometry, and protein interfaces, alongside DockQ v2^19^ for protein–nucleic acid interfaces. Scores were averaged across the five samples for each target or interface without applying confidence ranking (**Fig. 2b,c**; **Supplementary Table 10** and **Supplementary Data 4**). Three targets, representing 29 model–target combinations, were excluded due to evaluation script failures across all backends.

For the dedicated RNA evaluation, the PyTorch baseline was executed on 15 FoldBench RNA monomers using the same five seeds and five samples per seed as the primary FoldJet benchmarks. Mean lDDT values were calculated across all 25 samples per target, with performance differences evaluated using 95% paired bootstrap confidence intervals over target sets (**Supplementary Note 3** and **Supplementary Table 12**). Further details on full-benchmark ranking analyses and noise-only sampling experiments are archived in **Supplementary Note 3**.

### Fine-tuning comparison

We fine-tuned Protenix v1 from its released parameters across two runs to compare FoldJet kernels with PyTorch compiled using torch.compile (**Fig. 2e**). Both configurations employed step-level CUDA graphs across two H100 GPUs, an effective batch size of 256, a bfloat16 trunk, and a float32 diffusion head. Optimization followed the Protenix setup using the Adam optimizer with β_1_ = 0.9 and β_2_ = 0.95, a learning rate of 10^−3^ following 2,000 warm-up steps, gradient clipping at a norm of 10, and an exponential moving average decay of 0.999. The optimized loss function comprised diffusion, bond, distogram, pLDDT, PDE, resolved, and PAE components.

Both runs were initialized from the identical checkpoint and random seed. Because sample ordering depends strictly on the random seed, GPU rank, and data stream position, both runs processed identical training sequences. Training was stopped after comparable wall-clock durations of 43 to 44 hours, fully within the initial 2,000-step warm-up phase. Across the 433 shared optimizer steps, mean total losses differed by only 0.01%, exhibiting a stepwise Pearson correlation of 0.98. Figure 2e presents the per-step total loss along with 10-step trailing averages, while five primary loss components are provided in **Supplementary Fig. 21**.

### Use of generative AI

During the preparation of this work, the authors used Gemini (Neon), Claude Code (Anthropic; Sonnet 5.5) and GPT-6.2-sol (OpenAI) to assist with revising the manuscript text. AI agents were used for kernel development, as described in Methods, and AI tools assisted with benchmark analysis. The authors reviewed and verified the resulting code, analyses and text, made revisions as needed, and take full responsibility for the content of this work.

## Data availability

The FoldBench inputs, ground-truth structures and evaluation code are those of FoldBench^15^. Source Data are provided with this paper. Supplementary Data 1–4 give the timings of the fastest other public implementation at each tested length, the run time of every model on the 27 FoldBench targets, the paired operation speed-ups, and the scores of every target. The measurement records behind every result are in the repositories listed under Code availability. They cover the timings and accuracy of operations, the timings of whole models, the memory limits, the training runs, the comparisons of samples and the scores.

## Code availability

FoldJet Engine is available on PyPI as *foldjet-engine*, with prebuilt kernels for the NVIDIA H100, A100, RTX 5090 and B200. Its source code is available at https://github.com/CSSB-SNU/foldjet-engine. FoldJet, together with the benchmarking, analysis and plotting code used to generate the reported results and figures, is available at https://github.com/CSSB-SNU/foldjet.

Model weights are obtained from the respective developers under their applicable terms and are not redistributed; AlphaFold3 weights are obtained from Google DeepMind. FoldJet’s unified multi-model specification design and weight-conversion layout draw on af3-any-model (sokrypton/colabfold-jax, Apache-2.0), as documented in the repository’s THIRD_PARTY_NOTICES.md. Anthropic’s kernels and NVIDIA cuEquivariance are used as released under their respective licenses.

## Acknowledgements

This work was supported by the Institute of Information & communications Technology Planning & Evaluation (IITP) [RS-2023-00220628, RS-2025-25442149], the Advanced GPU Utilization Support Program [02-26-01-0152], and the Korea Basic Science Institute(National research Facilities and Equipment Center) [RS-2024-00401698] funded by the Korea government (Ministry of Science and ICT). We thank the authors of af3-any-model / colabfold-jax (Sergey Ovchinnikov, Milot Mirdita, Martin Steinegger and collaborators) for openly releasing their unified AlphaFold3-family framework, weight converters and Chai-1 reconstruction under Apache-2.0, which greatly facilitated multi-model integration in FoldJet.

## Author contributions

S.P. designed the study, developed FoldJet Engine and FoldJet, performed the experiments and analyzed the data. M.B. supervised the project. S.P. and M.B. wrote the manuscript.

