## supplementary information for "Accelerating training and inference across AlphaFold3-style models via kernel and pipeline optimization"


### Supplementary Notes

#### Supplementary Note 1. Full-model inference and training performance

##### Inference across input lengths

The inference benchmarking detailed in Fig. 1b measures the effect of replacing the kernels on full-model runtime. FoldJet and its PyTorch backend shared an identical codebase, incorporating torch.compile and CUDA graph optimizations. A distinct, independently optimized implementation was evaluated for the Anthropic kit. Inputs ranging from 128 to 2,048 tokens were generated by repeating the azurin monomer (PDB 5I28) while preserving chain composition. For each model, median H100 speed-ups were computed exclusively over input lengths completed across all three implementations. These medians demonstrated speed-ups ranging from 3.9× to 6.6× relative to compiled PyTorch, and 1.5× to 5.2× relative to the Anthropic kit. Per-length latency metrics separate execution speed on fixed inputs from the maximum sequence length each backend can run (Supplementary Fig. 3 and Supplementary Table 1).

Supplementary Fig. 4 illustrates performance across five model series on four GPU architectures. Missing points and truncated curves reflect execution limits. The OpenFold3 preview 2 kit encountered execution failures at 512 tokens on the A100 GPU but successfully processed larger input dimensions. On the RTX 5090 workstation, a 16 GB of host RAM prevented loading ESMFold2 and its Fast variant. Certain Anthropic kits lacked GPU architecture support or operated with specific kernels disabled. For Boltz-2, Chai-1 and

RoseTTAFold3 on the B200 GPU, FoldJet executed each sequence length in an isolated process to prevent non-finite outputs induced by CUDA graph replays across varying input dimensions.

#### Execution performance and completion rates on FoldBench targets

A 27-target panel was constructed by sampling the 10th, 50th, and 90th token-count percentiles across nine FoldBench task domains (Supplementary Table 2). Supplementary Data 2 details eager-mode warm inference latencies categorized by GPU architecture, target identity, and backend implementation. On the H100 GPU, FoldJet successfully evaluated all 297 model–target combinations (11 models × 27 targets). Conversely, the PyTorch backend completed 245 evaluations, and ran out of memory on 52. All 245 model–target pairs that both backends completed were used for the structural comparison in Note 3 (Supplementary Table 3).

#### FP8 inference and memory limits

For the compiled FP8 performance analysis presented in Supplementary Fig. 5 and Supplementary Table 4, the 27 FoldBench targets were evaluated using FP8 and bf16 kernels integrated with torch.compile and CUDA graphs across H100, RTX 5090, and B200 GPU architectures. Mean structural score variations were quantified relative to bf16 baseline values, with 95% bootstrap confidence intervals derived across all evaluable model–target pairs.

At a sequence length of 2,048 tokens, the optional FP8 path reduced compiled inference time by 8–22% on the H100, 8–16% on the RTX 5090, and 3–20% on the B200 across the benchmarked model suite (Supplementary Fig. 5a). Aggregate compiled inference time across the 27 FoldBench targets, excluding those that ran out of GPU memory, decreased by 6–16% on the H100 GPU. On the B200 GPU, the FP8-to-bf16 latency ratio ranged between 0.91 and 1.05, with Chai-1 exhibiting a 5% latency increase under FP8. Within the compiled H100 evaluations, the mean shift in monomer lDDT was −0.009 across 99 evaluations (FP8 relative to bf16; 95% bootstrap confidence interval: −0.013 to

−0.005). Supplementary Fig. 5b,c and Supplementary Table 4 provide comprehensive timing and structural accuracy breakdowns.

The optional FP8 inference pipeline computes the majority of matrix multiplications within triangle operations, transition layers, MSA modules, and transformer blocks in FP8 using static or bound-derived scaling factors. Precision dispatch is conditioned on GPU architecture, operational kernel, and sequence length. The FP8 execution path is active for sequence lengths ≥256 tokens on the H100. For triangle operations, activation thresholds are established at 512 and 1,024 tokens on the B200, and 256 and 640 tokens on the RTX 5090. Pair-weighted averaging operations remain restricted to bf16 precision on the B200, as do transition blocks on the RTX 5090. Memory allocation experiments detailed in Supplementary Fig. 6 characterize the maximum computable sequence dimensions per backend.

In these evaluations, azurin chains were incrementally appended in 128-token increments. Each model and backend performed a single forward pass per tested sequence scale. Memory limits were measured by increasing chain counts until an initial out-of-memory error was encountered, followed by binary search refinement of the interval between maximum successful and minimum failed chain dimensions. Across all evaluated model–GPU configurations, FoldJet operating in bf16 precision accommodated larger structural assemblies than PyTorch. Specifically for AlphaFold3, the bf16 memory capacity limits were established at 5,120 tokens on the H100, 4,736 on the A100, 3,200 on the RTX 5090, and 7,168 on the B200 GPUs.

#### GPU-hours for the complete benchmark

Figure 1d summarizes total GPU time across all 1,522 targets, incorporating five random seeds and five diffusion samples per seed using standardized AlphaFold3 parameters. Both pipelines executed 11 trunk iterations and 200 diffusion steps per sample. Reported GPU-hour metrics including model loading and compilation. The reference kit consumed 12.95 GPU-hours in standard mode, plus an additional 1.51 GPU-hours in memory-saving mode for 16 targets that failed initial structural generation. FoldJet registered total execution times of 9.44 GPU-hours in bf16 and 7.76 GPU-hours in FP8, compared to 14.5 GPU-hours for the reference kit. FoldJet was deployed across two H100 GPUs with four pipeline optimizations, so the saving relative to the kit comes from both the kernels and the pipeline.

To separate the pipeline from the kernels, the bf16 run was repeated with FoldJet’s four pipeline optimizations switched off and then switched on one at a time (Supplementary Fig. 9). With all four off, FoldJet processed the targets in the order of the input list, as the Anthropic kit does, and took 11.73 GPU-hours. Running targets in order of size, which avoided recapturing CUDA graphs for nearly every target, reduced this to 10.41 GPU-hours. Batching the diffusion of the five seeds of small targets and running up to three small targets concurrently with NVIDIA Multi-Process Service brought it to 9.97 GPU-hours; both made each small target faster, but small targets take a small share of the total time. Overlapping CPU-side output processing with GPU computation gave 9.44 GPU-hours in bf16 and 7.76 GPU-hours in FP8 without changing any output.

#### Training throughput and capacity

The training throughput benchmark in Fig. 1c evaluated eight FoldBench inputs (268–384 tokens) padded to a uniform sequence length of 384 tokens, each incorporating 48 diffusion augmentations. Timed optimizer steps evaluated memory-resident tensors and excluded data loading overheads. On the H100 GPU, FoldJet recorded execution latencies of 0.81 s per AlphaFold3 example and 0.79 s per Protenix v1 example, representing 3.1× and 2.9× speed-ups over compiled cuEquivariance, respectively. FoldJet processed all 48 diffusion augmentations concurrently within a single pass, whereas the baseline framework partitioned augmentations into two batches of 24 to fit in memory. On the RTX 5090 GPU, all functional backends required partitioning into six batches of eight augmentations. FoldJet achieved a latency of 1.76 s per AlphaFold3 example on the RTX 5090, compared to 2.51 s on the H100 and 5.14 s on the A100 for compiled cuEquivariance (Supplementary Fig. 7).

Supplementary Fig. 8 demonstrates strategies for leveraging the memory efficiency achieved during Protenix v1 training. Maximum crop dimensions and trunk depth limits were determined using the binary search protocol defined for inference bounds. On a single H100 GPU with an MSA depth of 1,024, the maximum trainable crop size under activation checkpointing expanded from 704 tokens with compiled PyTorch to 1,088 tokens with compiled cuEquivariance and 1,152 tokens with FoldJet. At a fixed crop size of 384 tokens without activation checkpointing, corresponding maximum trunk capacities were 5, 25, and 54 Pairformer blocks, respectively. Valid configurations were required to sustain three consecutive optimizer steps yielding finite loss values and gradient norms. Float32 transitions in these evaluations were executed via Triton kernels.

#### Supplementary Note 2. Performance of shared model operations

##### Coverage across model architectures

All 11 evaluated architectures incorporate triangle multiplication and attention mechanisms with pair bias. Variations among models are concentrated in triangle-attention variants and diffusion-transformer modules. Supplementary Fig. 2 maps the specific kernel types utilized by each model within the unified pipeline represented in Fig. 1a. FoldJet Engine provides forward and backward kernel implementations for all 22 operation types specified in this schema. Automated coding agents iteratively optimized kernel implementations against empirical GPU performance profiles, execution latency measurements, and numerical validation checks (Supplementary Fig. 1).

Development optimization targets had to satisfy a strict speed hierarchy on all four GPUs: CUDA implementations were required to outperform Triton kernels, which were in turn required to surpass PyTorch execution by a minimum throughput margin of 2%. This performance hierarchy was systematically validated across all four target GPU architectures, with permitted exceptions limited to LayerNorm, RMSNorm, short sequence lengths (≤256 tokens), and a single memory-bandwidth-constrained elementwise operation. Across 2,992 evaluated configurations per GPU on H100 and A100 systems, all cases passed this gate during development. Outperforming both Anthropic kernel implementations and cuEquivariance served as a primary optimization objective; sub-optimal cases were profiled and refactored iteratively. In final H100 and A100 measurements, cases failing to meet this performance threshold were confined to

LayerNorm primitives and two H100 transition cases, the latter displaying minor performance regressions bounded at 2.6%. Explicit software dependency versions were documented for all benchmark runs, with any library updates triggering full benchmark re-evaluation.

#### Memory traffic in triangle operations

At a dimension of 1,024 tokens and 128 channels, a single bf16 pair tensor requires 0.27 GB of memory allocation. Eager PyTorch executes triangle operations via un-fused kernel sequences, writing intermediate pair-sized tensors to global GPU memory prior to subsequent read operations. In contrast, FoldJet's fused triangle multiplication integrates input normalization, gated projections, and sequence masking, dispatches tensor contractions via cuBLAS, and fuses subsequent output normalization, projection, gating, and residual additions. Fused triangle attention normalizes inputs within register memory and accumulates attention matrix scores directly with pair bias terms. Fused transitions compute SwiGLU activations entirely in register space. Similarly, grouped GEMMs in outer product mean computations and gated products in MSA pair-weighted averaging remain on-chip. Backward pass kernels preserve minimal state variables—such as normalization statistics and projected feature planes—and recompute projections or attention probabilities dynamically during gradient computation.

With bf16 operands, matrix multiplications accumulate intermediate results in float32 precision, as do LayerNorm and softmax reduction statistics. Float32 primitives utilize TF32 execution when enabled. Within the AlphaFold3 diffusion module, training routines explicitly disable TF32 for float32 transition operations to enforce strict IEEE float32 compliance.

On the H100 GPU at 1,024 tokens, triangle multiplication incurred 33.63 GB of memory traffic under eager PyTorch, compared to 2.39 GB under FoldJet. Triangle attention generated 131.06 GB and 2.94 GB of memory traffic, respectively, representing a 45-fold reduction in data transfer. Fused triangle multiplication reached 51% of theoretical tensor-core compute peak at 1,024 tokens and 60% at 2,048 tokens. Supplementary Fig. 10 and Supplementary Table 5 correlate measured memory traffic with floating-point operation counts and execution latencies. Supplementary Fig. 11 evaluates peak memory allocation per operation call across inference and training modes. Peak memory was defined as the maximum memory overhead allocated during a single kernel invocation.

#### GPU-specific and portable kernels

Implementation guidelines mandated the utilization of architecture-specific hardware capabilities, such as the asynchronous matrix-multiply (wgmma) and memory-copy (Tensor Memory Accelerator) instructions of the H100. H100 kernel designs were derived from B200 structural patterns, whereas RTX 5090 kernels were adapted from A100 baselines. On the H100, dedicated warp groups load memory tiles asynchronously via the Tensor Memory Accelerator (TMA) while concurrent warp groups execute tensor core operations on loaded tiles. A100 kernels utilize asynchronous copy primitives and warp-level matrix instructions. The RTX 5090 target compiles A100 source code under reduced shared memory allocations, whereas B200 kernels leverage fifth-generation tensor-core instructions and enhanced TMA capabilities. Parameter sweeps for triangle operations in Supplementary Figs. 12–15 document latency variations across token counts and pair channel dimensions for FoldJet CUDA, cuEquivariance, and Anthropic inference kernels. Benchmark sweeps adhered to the timing protocol detailed in Methods under “Operation benchmarks”. H100 inference benchmarks additionally incorporate FoldJet FP8 execution data. Supplementary Figs. 16–19 incorporate portable FoldJet Triton kernel metrics. Specific LayerNorm operations on the B200 architecture utilized FoldJet Triton implementations based on empirical throughput superiority.

#### Comparisons across operation types

Supplementary Figs. 16–19 report measured speed-up factors relative to eager PyTorch baselines across H100, A100, RTX 5090, and B200 architectures for standalone inference and combined forward–backward execution. For instance, FoldJet CUDA kernels achieved a geometric mean speed-up of 11.1× in inference and 8.8× in training for triangle multiplication on the H100 GPU. Each cell represents the geometric mean speed-up across benchmark configurations evaluated against paired eager PyTorch baselines. Because evaluable configuration sets vary by backend, Supplementary Data 3 provides explicit paired evaluation counts, geometric means, range bounds, and CUDA superior-count statistics.

On the H100 GPU, operation-level geometric mean speed-up factors across shared benchmark configurations ranged from 1.3× to 9.4× relative to Anthropic kernels, and from 1.2× to 5.4×

relative to cuEquivariance in inference mode. In training mode, speed-up factors ranged from 1.7× to 3.5× across the 12 operation types supported by cuEquivariance. Specific configurations may depart from these aggregate metrics, including LayerNorm operations and two H100 transition kernel cases. Supplementary Fig. 20 provides comparative performance analyses against twelve additional publicly available kernel implementations at a benchmark length of 1,024 tokens. Supplementary Table 6 lists their repositories and versions, while Supplementary Data 1 details performance metrics across additional sequence lengths of 512 and 2,048 tokens.

The twelve additional open-source implementations evaluated included DeepSpeed4Science EvoformerAttention, MegaFold custom kernels, and the NVIDIA BioNeMo Inference Runtime; explicit software versions and implementation parameters are specified in Supplementary Table 6. Execution latencies were measured at standard AlphaFold3 parameter settings across sequence lengths of 512, 1,024, and 2,048 tokens using three repetitions of 20 kernel invocations. Verification confirmed that CUDA graph replays correctly captured target kernels and reproduced eager-mode outputs. DeepSpeed4Science EvoformerAttention launches kernel calls outside the captured stream context and cannot execute within CUDA graphs; reported timings for this implementation reflect eager-mode execution (Supplementary Fig. 20 and Supplementary Data 1).

#### Supplementary Note 3. Fidelity of predictions and training

##### Released models and individual operations

To isolate variations arising from model integration versus kernel substitution, structural predictions were validated against reference baselines. Supplementary Table 7 compares FoldJet model predictions against official release implementations across representative benchmark targets. Acceptable structural deviation thresholds were scaled relative to the empirical variance observed across reference release samples. All 42 evaluated model–target test cases met the predefined structural criterion, and 41 also met the pLDDT criterion. A single confidence metric divergence was identified: for OpenDDE evaluated on target 5I28 without MSA input, mean pLDDT was 71.13 for the reference release versus 68.37 for FoldJet (predefined tolerance: 2.0 pLDDT points). The identical model configuration passed all validation thresholds when supplied with a shared MSA input.

Supplementary Table 8 quantifies output tensor numerical fidelity—and parameter/input gradient fidelity in training mode—against float64 PyTorch reference values computed on identical inputs. Error metrics were calculated as the maximum absolute elementwise deviation divided by the maximum absolute reference magnitude. Numerical accuracy thresholds were defined as the maximum of PyTorch's native precision error or a fixed tolerance limit (0.008 for bf16; 0.00001 for float32). Evaluated cases within this threshold were classified as 'accurate'; cases exceeding the threshold but remaining within a 5× factor were classified as 'medium'; and cases exceeding 5× tolerance were classified as 'low'. Accuracy distributions were tallied separately per GPU architecture and backend execution environment. Among 3,946 H100 CUDA evaluations, 2,833 met the 'accurate' criteria, 1,109 were classified as 'medium', and 4 cases were categorized as 'low'. Figure 2a illustrates how numerical precision variations accumulate across complete model prediction pipelines when holding initial diffusion noise tensors constant.

#### Loss trajectories under the same fine-tuning budget

In Fig. 2e, Protenix v1 fine-tuning was initiated from a unified weight checkpoint and executed using an identical data ingestion order across two H100 GPUs. FoldJet reduced per-step optimizer latency from 369 s to 108 s. Over a 43–44 h execution window, FoldJet completed 1,424 optimization updates, compared to 433 updates completed by compiled PyTorch. Across the 433 shared optimization steps, mean aggregate loss values differed by 0.01%, exhibiting a Pearson correlation coefficient of 0.98. Supplementary Fig. 21 details trajectories across the five primary loss components, which demonstrated Pearson correlation coefficients ranging from 0.93 to 0.99. Both training runs concluded within the initial 2,000-step learning-rate warm-up phase.

#### Coordinate and confidence differences across models

Fixing initial diffusion noise vectors within paired prediction runs isolates backend-dependent structural variation from stochastic sampling noise. Independently sampled PyTorch predictions generated for identical targets establish the baseline structural variance inherent to diffusion stochasticity. The 245 evaluable model–target combinations yielded five paired prediction runs each, providing 1,225 pairwise comparisons per precision setting against FoldJet's PyTorch backend (Fig. 2a). The five independent PyTorch samples yielded 10 intra-target sample pairs per combination, totaling 2,450 reference pairs. Median $C\alpha/C1'$ RMSD was 0.34 Å for bf16 and 0.49 Å for FP8, compared to an intra-backend PyTorch sampling variation of 1.47 Å. Corresponding 90th-percentile RMSD metrics were 3.00 Å, 4.37 Å, and 16.25 Å, respectively (Supplementary Table 9).

Supplementary Figs. 22–24 break down structural differences across individual models, FoldBench task categories, and confidence metrics. For each prediction pair, pLDDT differences were calculated as mean absolute atomwise deviations, and PAE differences were averaged over all token pairs. Median pLDDT deviations were 0.21, 0.44, and 0.37 points for bf16, FP8, and independent PyTorch sample pairs, respectively. Median PAE deviations were 0.12 Å, 0.25 Å, and 0.30 Å across the same comparison groups. Comparative evaluations for Anthropic kernels utilized kernels integrated directly within FoldJet, with PyTorch handling non-supported operations. Fallback operations encompassed conditioned transitions, specific transition and outer-product mean shapes, MSA pair-weighted averaging, Chai-1 token transformer key masking, and isolated triangle operation/attention invocations. Holding input sequences and diffusion noise constant, this comparison yielded 1,155 evaluable prediction pairs.

#### Scores against experimental structures

The structural evaluations in Fig. 2b,c score predicted coordinates against experimental structures, averaging metrics across five generated samples prior to backend comparison. Three targets (representing 29 model–target pairs) failed metric computation and were excluded from comparative scoring. Relative to eager PyTorch, mean bf16 score shifts were +0.0021 for monomer lDDT (98 evaluations), +0.0063 for interface DockQ (124 evaluations), and +0.0033 for ligand lDDT-PLI (39 evaluations). FP8 execution reduced mean monomer lDDT by 0.011 relative to eager PyTorch (whereas Note 1 FP8 comparisons evaluate shifts relative to compiled bf16 baselines). Supplementary Fig. 25 and Supplementary Table 10 detail metric-specific distributions and evaluation sample counts. Supplementary Data 4 lists specific target assemblies and interface definitions contributing to these summary statistics.

#### Top-ranked structures on the full benchmark

Supplementary Fig. 26 summarizes accuracy metrics for top-ranked AlphaFold3 predictions across all 1,522 FoldBench targets, and Supplementary Table 11 presents task-level score differences alongside 95% bootstrap confidence intervals. Following FoldBench conventions, full-benchmark monomer lDDT values in this section, Supplementary Fig. 26 and Supplementary Tables 11–12 are scaled by 100 (0–100 scale, denoted in points) to align with interface success rates (%), whereas the 27-target comparisons above and the per-target noise-sensitivity analysis below use the native 0–1 lDDT scale. The ranking score formulation integrates 0.8 ipTM + 0.2 pTM (or pTM alone for single-chain targets), adds 0.5× the disordered residue fraction, and subtracts 100 points in the presence of interchain clashes. FoldJet structures were rescored post-prediction using standard AlphaFold3 scoring routines. For target 8g88, ranking relied exclusively on confidence-head metrics. In a validation subset of 1,814 samples across 75 targets, structure-derived score terms matched standard AlphaFold3 outputs identically, selecting the same top-ranked sample in all 75 target cases.

Paired 95% target-bootstrap confidence intervals for top-ranked bf16 versus reference kit predictions spanned zero across eight of nine FoldBench tasks. Across 15 RNA monomer targets, mean top-ranked lDDT scores were 63.9 for the reference kit, 59.0 for FoldJet PyTorch, and 60.7 for FoldJet bf16 (0–100 scale). Averaging metrics across all 25 samples per target yielded overall mean lDDT scores of 60.7, 60.5, and 60.8, respectively. Within individual targets, ranking scores displayed weak correlation with experimental lDDT metrics (median Spearman rank correlation = −0.06 for the reference kit; 0.14 for FoldJet bf16). A noise-sensitivity control experiment held trunk embeddings fixed and sampled 20 diffusion trajectories per monomer target using the PyTorch backend from a single MSA and trunk execution pass. The median intra-target standard deviation of lDDT (0–1 scale) was 0.029 across 15 RNA monomers and 0.0038 across 333 evaluable protein monomers (Supplementary Fig. 27).

Target bootstrap confidence intervals were constructed using 5,000 paired resamples with replacement. In two-stage bootstrap analyses, five random seed executions per backend were resampled with replacement within each drawn target prior to top-ranked sample selection. For the top-ranked RNA monomer lDDT difference of −3.2 points (bf16 relative to kit), target-only resampling yielded a 95% interval of −5.7 to −1.0 points. Two-stage resampling across targets and seeds expanded the confidence interval to −4.9 to +1.5 points, reflecting sensitivity to top-sample ranking selection. For FP8 execution, top-ranked RNA monomer score deficits averaged −5.9 points relative to the reference kit, with the two-stage bootstrap interval excluding zero (−7.9 to −0.7 points). This score reduction persisted when evaluating all 25 generated samples: relative to FoldJet PyTorch, mean FP8 RNA monomer lDDT decreased by 1.4 points (95% bootstrap interval: −3.0 to −0.2; Supplementary Table 12). We therefore keep bf16 as the default.

### Supplementary Figures

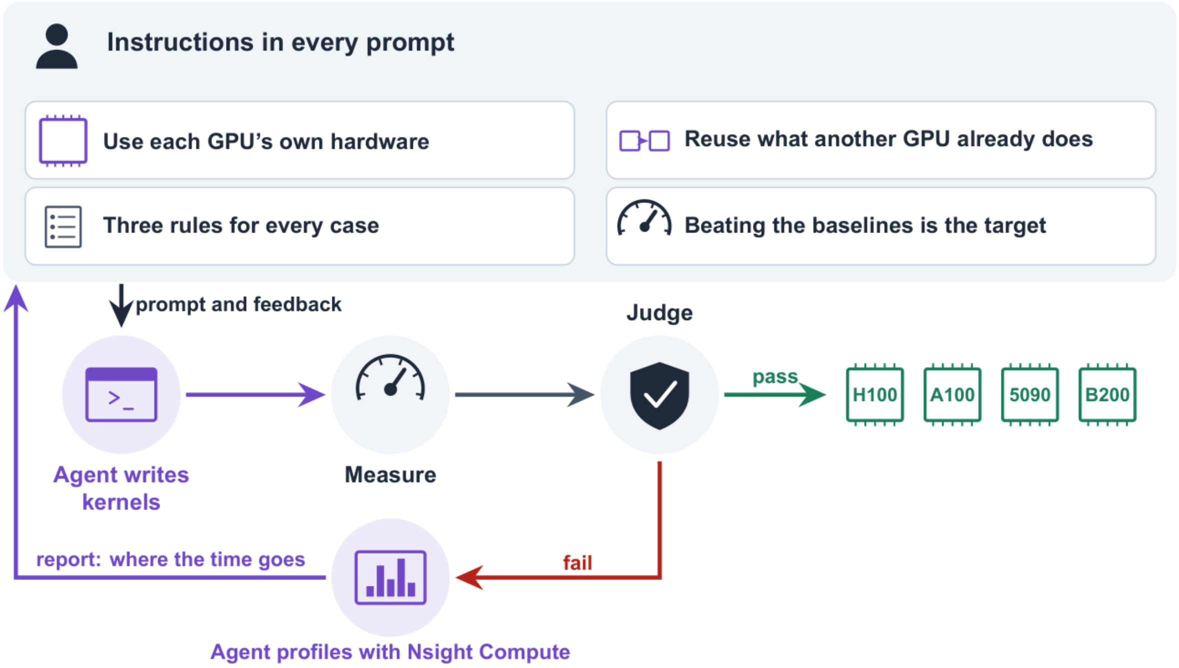


**Supplementary Figure 1. Profile-guided development of the kernels in the automated workflow.** Standing instructions (top) guide coding agents to generate and refine kernels based on automated profiling and numerical checks (bottom). Failed cases return to the agents with performance profiles, whereas passing kernels are accepted across GPUs.

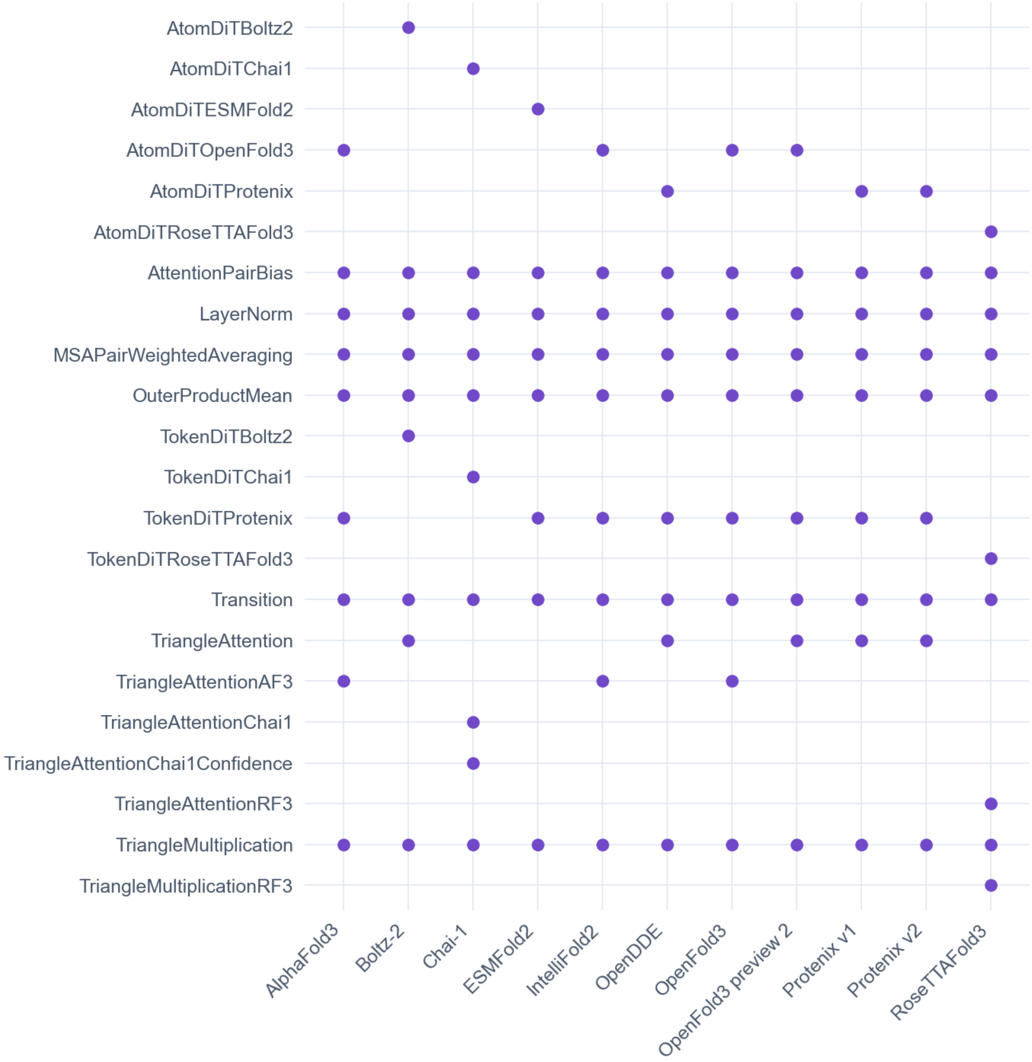


**Supplementary Figure 2. Operation types used by the eleven models.** A dot marks each FoldJet Engine operation type in a row that the model in the column uses. AtomDiT and TokenDiT are the atom and token transformers of the named model. Our CUDA kernels implement all 22 types for inference and training. Anthropic's kernels provide 20 of them for inference but almost none for training. NVIDIA cuEquivariance provides 12 and leaves out costly modules such as the outer product mean and the transitions.

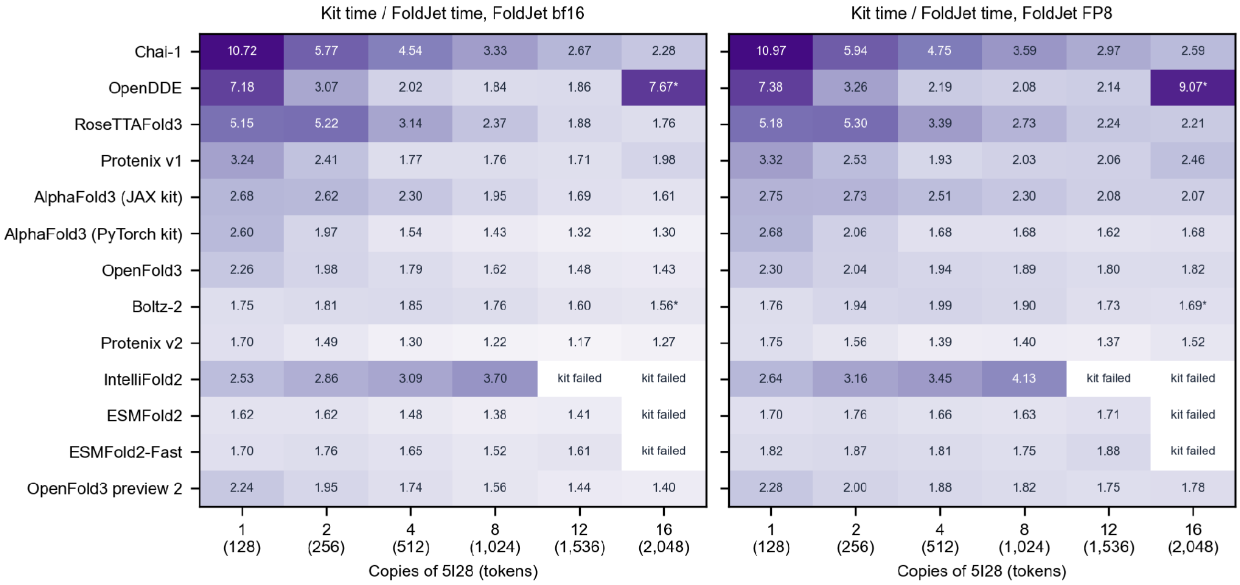


**Supplementary Figure 3. Whole models against the Anthropic kit.** Anthropic kit time divided by FoldJet time for 1 to 16 copies of 5I28 on an H100 for every Anthropic kit and the adapted kit of IntelliFold2 (Methods), with bf16 on the left and FP8 on the right. An asterisk marks the big mode of the Anthropic kit. FoldJet runs OpenFold3 and its preview 2 with the same code, so the preview 2 kit is compared with the FoldJet times of OpenFold3.

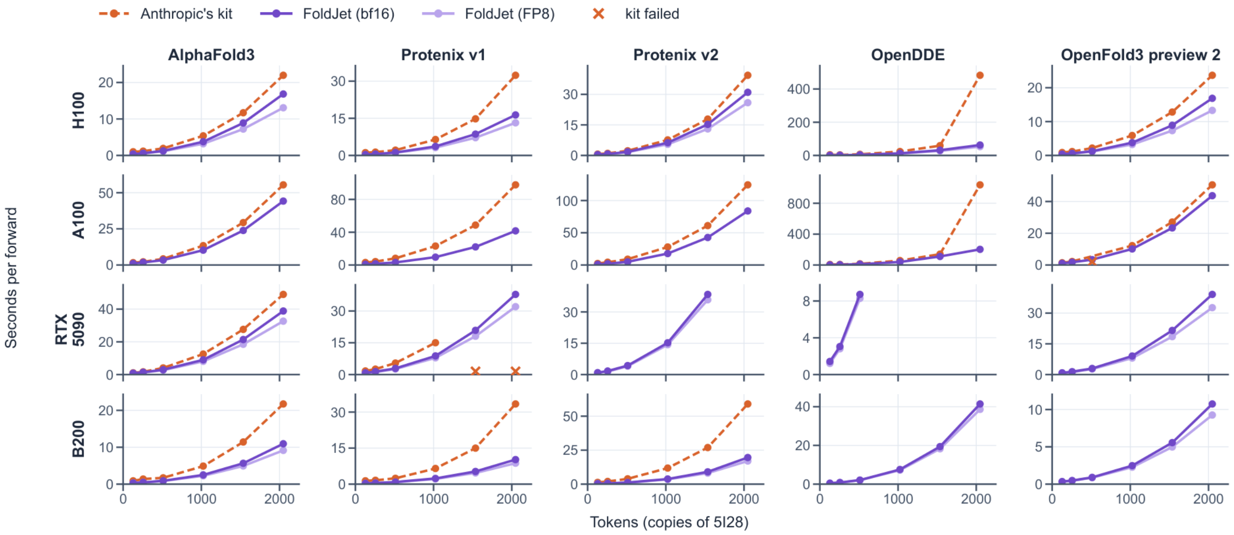


**Supplementary Figure 4. Whole models against the Anthropic kit on four GPUs.** Seconds per forward pass for five models on four GPUs. Dashed lines are the Anthropic kit and solid lines FoldJet with bf16 and FP8, and a cross marks a size at which the Anthropic kit failed (Supplementary Note 1). For AlphaFold3 this is the PyTorch version of the Anthropic kit. FoldJet runs OpenFold3 and its preview 2 with the same code and settings, so the FoldJet lines of OpenFold3 preview 2 are its OpenFold3 times. A missing orange line means that the Anthropic kit did not run on that GPU, and a violet line ends where FoldJet ran out of memory with CUDA graphs enabled.

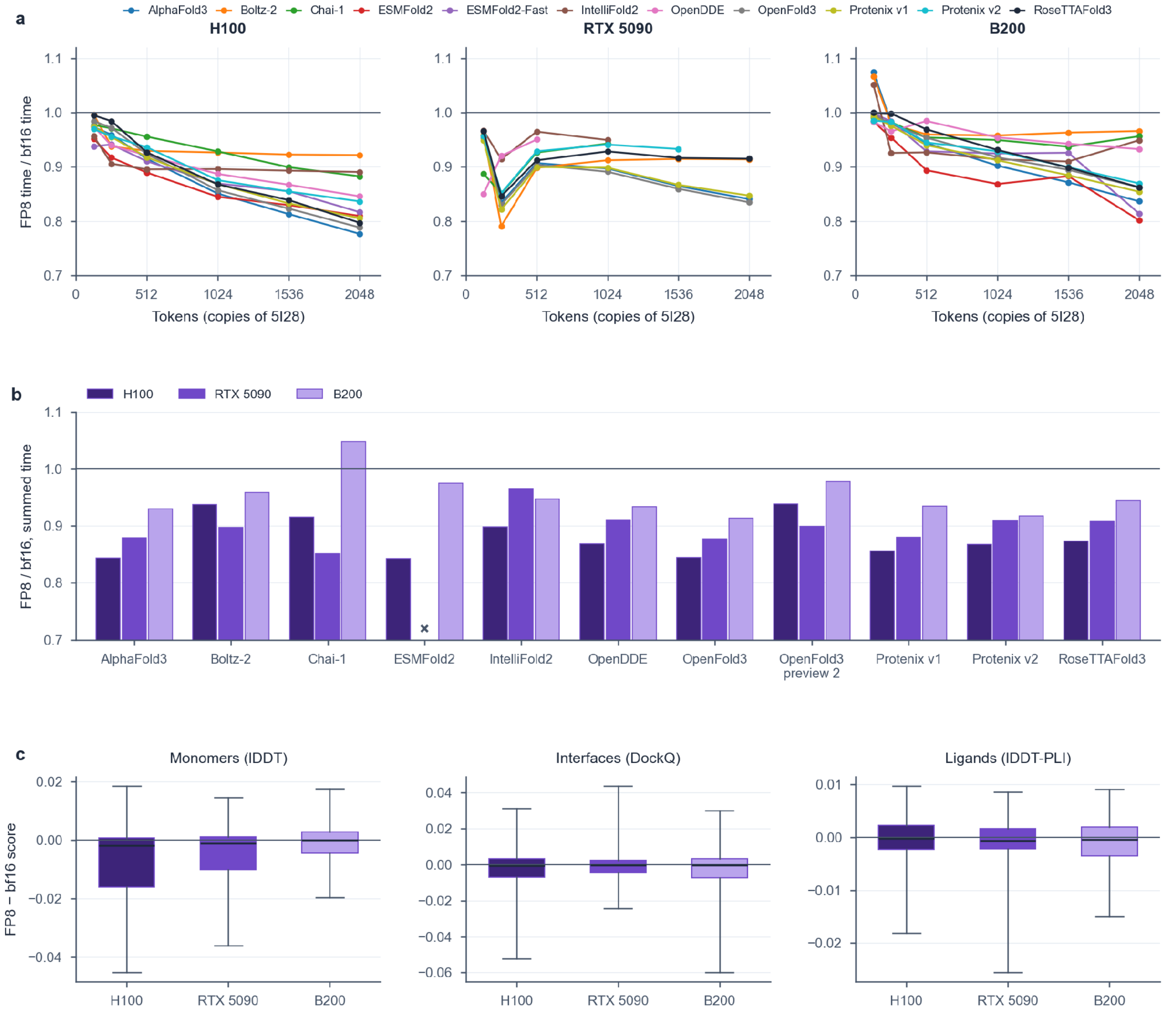


**Supplementary Figure 5. Effect of FP8 on compiled inference time and prediction scores.** a, FP8/bf16 runtime on azurin assemblies. b, Ratio of total runtimes across 27 FoldBench targets. A ratio below one indicates shorter runtime with FP8. c, FP8 minus bf16 score against the experimental structure. Boxes show quartiles, center lines medians and whiskers the 5th and 95th percentiles. Out-of-memory sizes are omitted; crosses mark models that were not run.

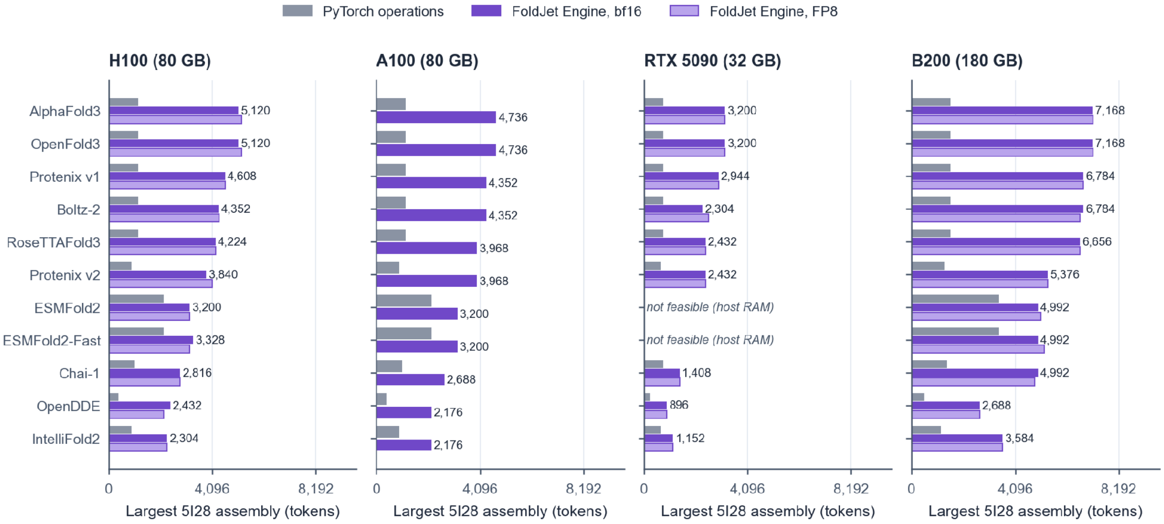


**Supplementary Figure 6. Largest assembly completed in inference.** Grey bars show PyTorch, dark violet bars FoldJet in bf16, and light violet bars FoldJet with FP8 where available. Labels give FoldJet bf16 limits in tokens. Each additional 5I28 chain adds 128 tokens. The maximum is the last size in an uninterrupted series of successful runs.

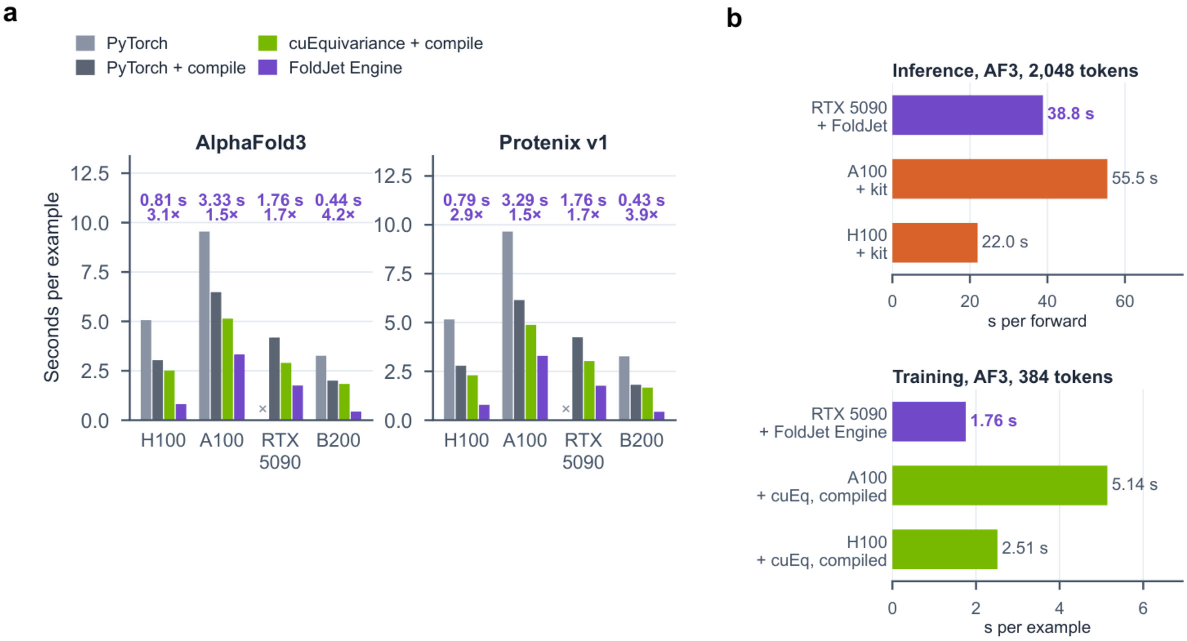


**Supplementary Figure 7. Training time per example and comparison across GPUs. a,** Seconds per training example at a padded length of 384 tokens. Violet labels give FoldJet time and its speed-up over the fastest alternative. A cross marks an eager PyTorch run that did not fit. **b,** AlphaFold3 inference at 2,048 tokens and training with FoldJet Engine on the RTX 5090 and with the fastest other backend on the H100 and A100 (the Anthropic kit for inference, compiled cuEquivariance for training). Labels give elapsed seconds.

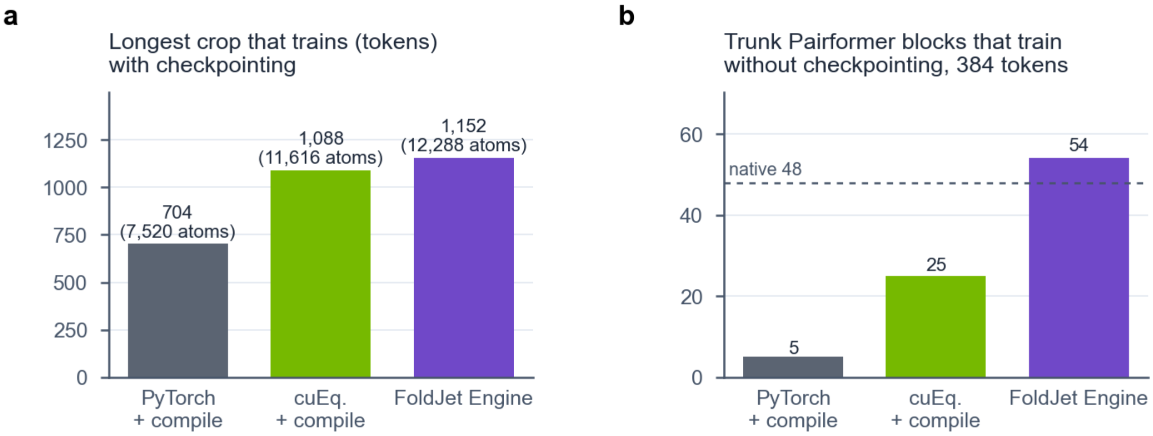



**Supplementary Figure 8. Training limit on one H100.** Protenix v1 with its training recipe. **a**, Longest crop that trains with activation checkpointing. **b**, Largest number of trunk Pairformer blocks that trains without checkpointing at 384 tokens.

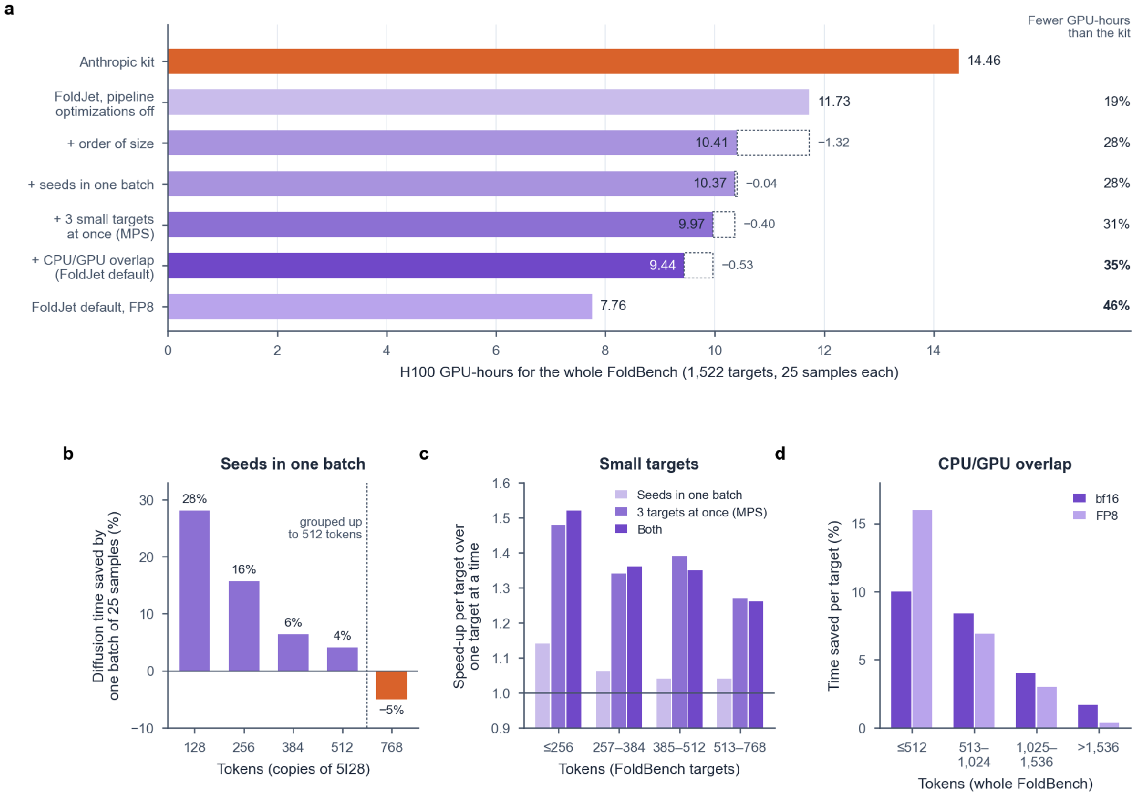



**Supplementary Figure 9. Pipeline optimizations on the full FoldBench.** **a,** H100 GPU-hours of AlphaFold3 for all 1,522 targets with the four pipeline optimizations switched on one at a time; dashed boxes show the saving of each step and the right column the reduction relative to the Anthropic kit. **b,** Diffusion time saved by running the samples of five seeds of 5I28 as one batch. **c,** Speed-up per target from seed batching and from three concurrent targets under NVIDIA Multi-Process Service on FoldBench targets of each size range. **d,** Time per target saved by the CPU/GPU overlap.

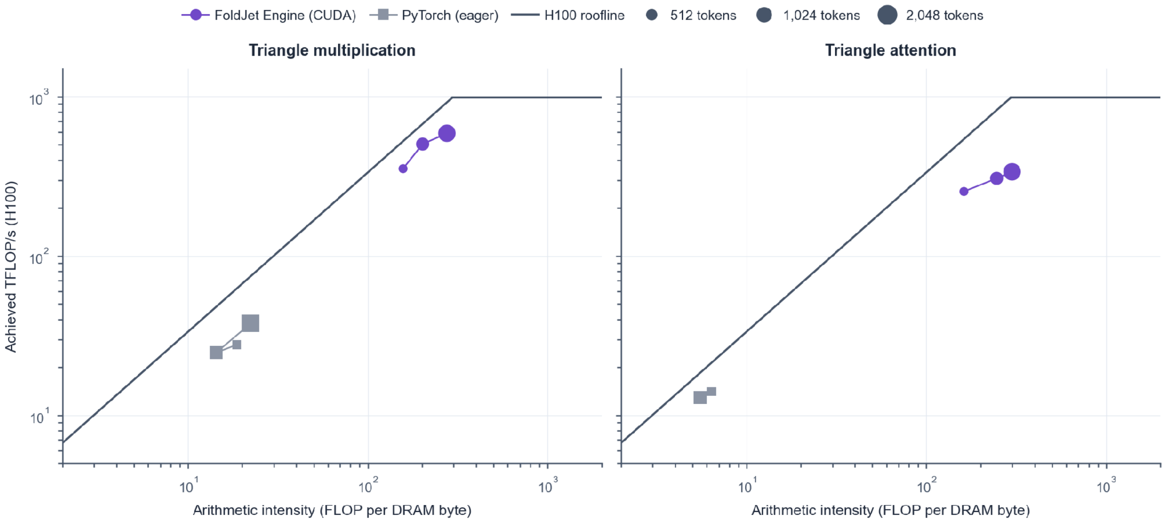


**Supplementary Figure 10. Roofline of the triangle operations on an H100.** Achieved throughput against arithmetic intensity for one inference forward pass at 128 pair channels, measured with Nsight Compute. Marker size gives the length, and the line is the H100 roofline with a BF16 tensor-core peak of 989 TFLOP/s and a memory bandwidth of 3.35 TB/s. Supplementary Table 5 gives the values.

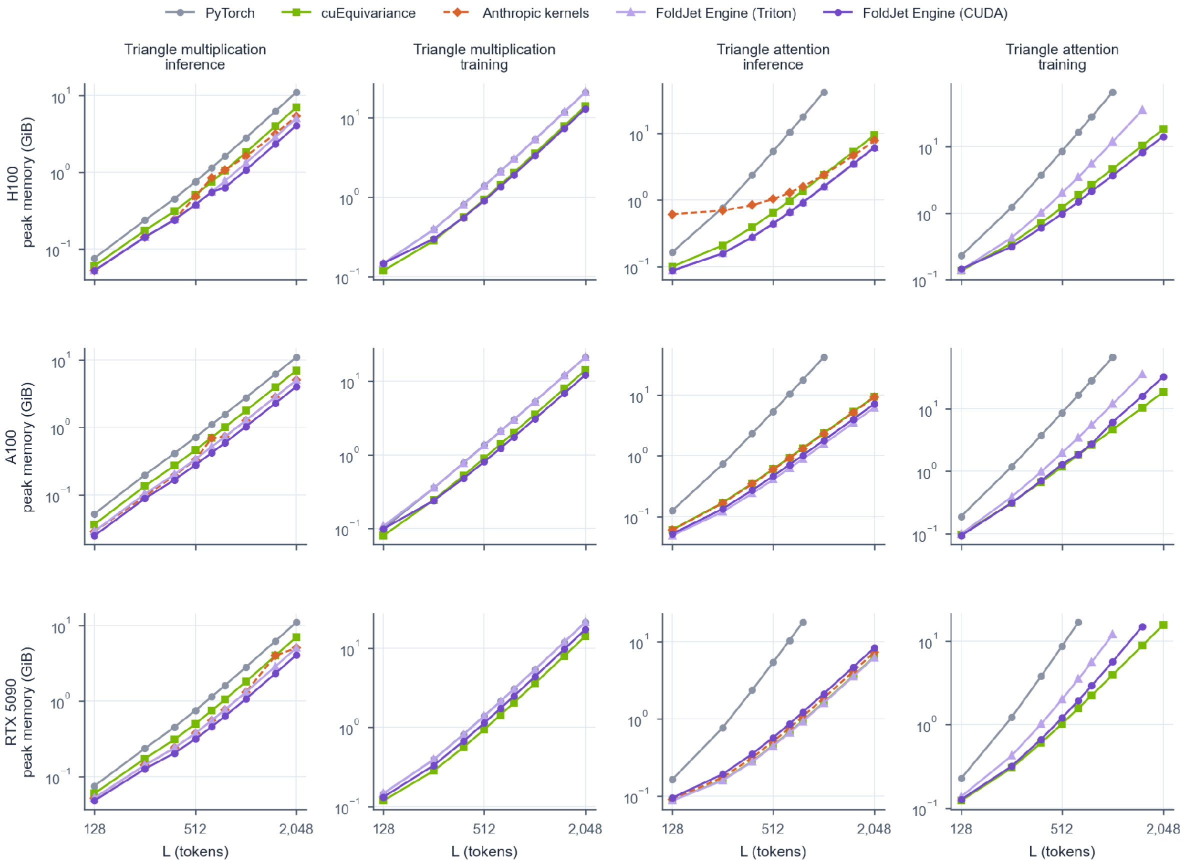


**Supplementary Figure 11. Peak allocation for triangle operations.** Peak allocated GPU memory per call at 128 pair channels on the H100, A100 and RTX 5090. Columns separate triangle multiplication and triangle attention in inference and training. Axes are logarithmic.

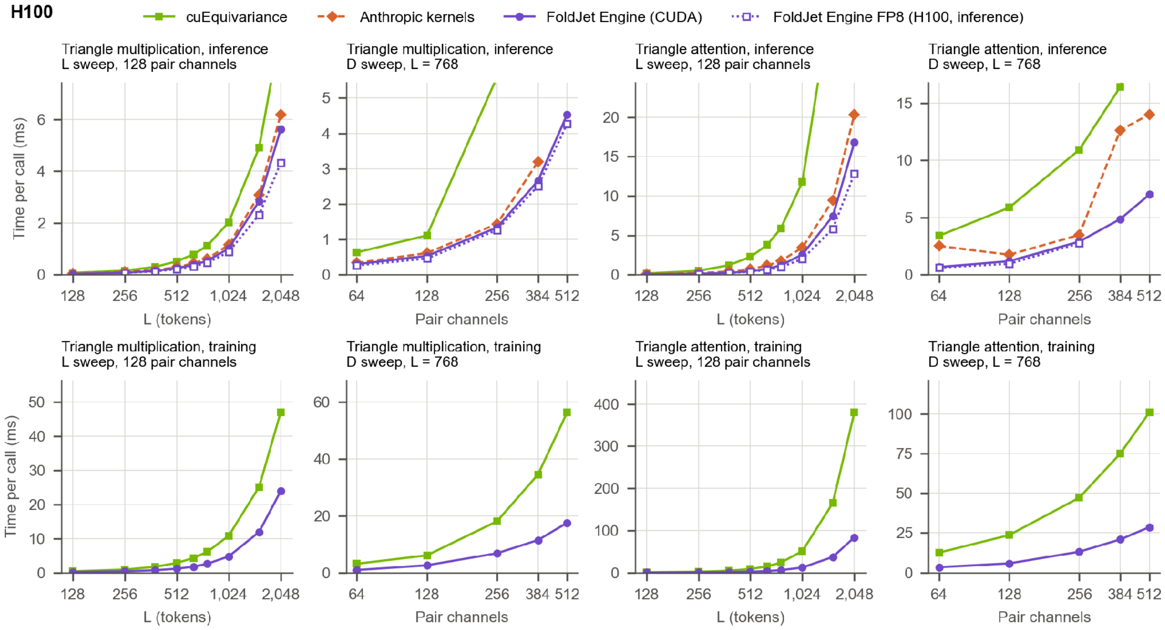


**Supplementary Figure 12. Triangle multiplication and triangle attention on an H100.** Median time per call against the number of tokens L at 128 pair channels and against the number of pair channels D at 768 tokens, in inference at the top and training at the bottom. Dotted lines show the FP8 path, and a missing point means that the backend does not provide the case or ran out of memory. The inference axes end at 1.2 times the slower of Anthropic's kernels and ours, so cuEquivariance can run off the top. Anthropic's kernels have no training path for these operations.

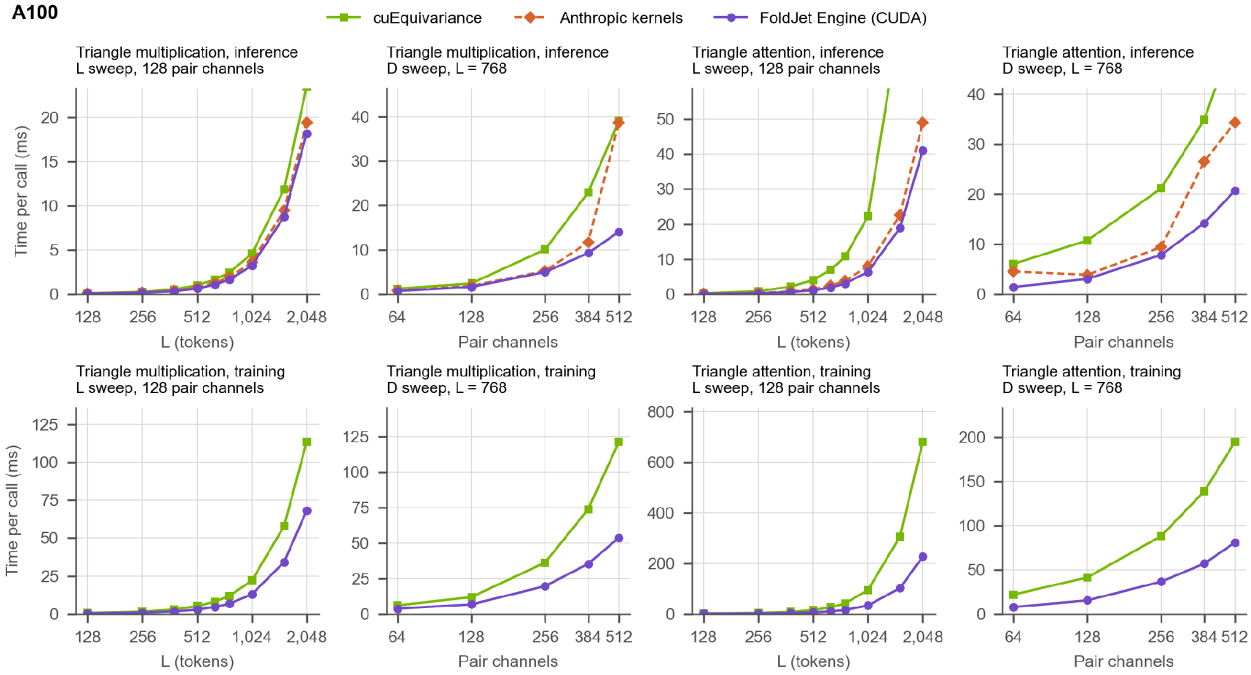


**Supplementary Figure 13. Triangle multiplication and triangle attention on an A100.** As Supplementary Fig. 12 on an A100, which has no FP8 tensor cores.

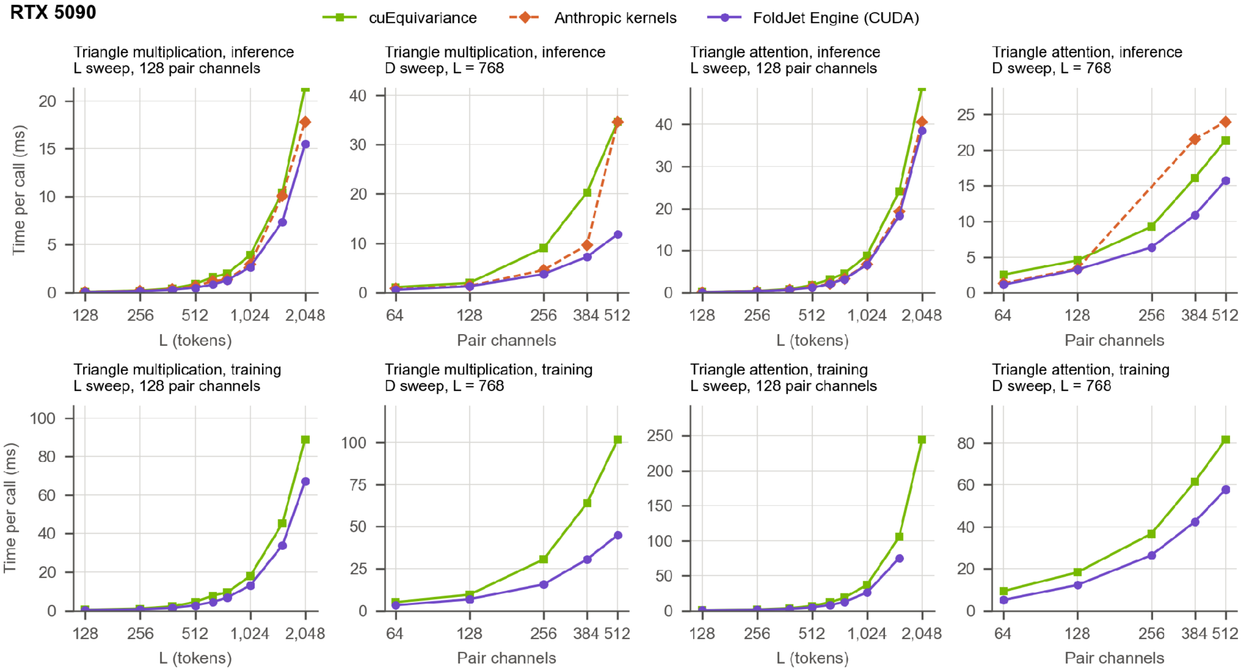


**Supplementary Figure 14. Triangle multiplication and triangle attention on an RTX 5090.** As Supplementary Fig. 12 on an RTX 5090 without FP8 sweeps.

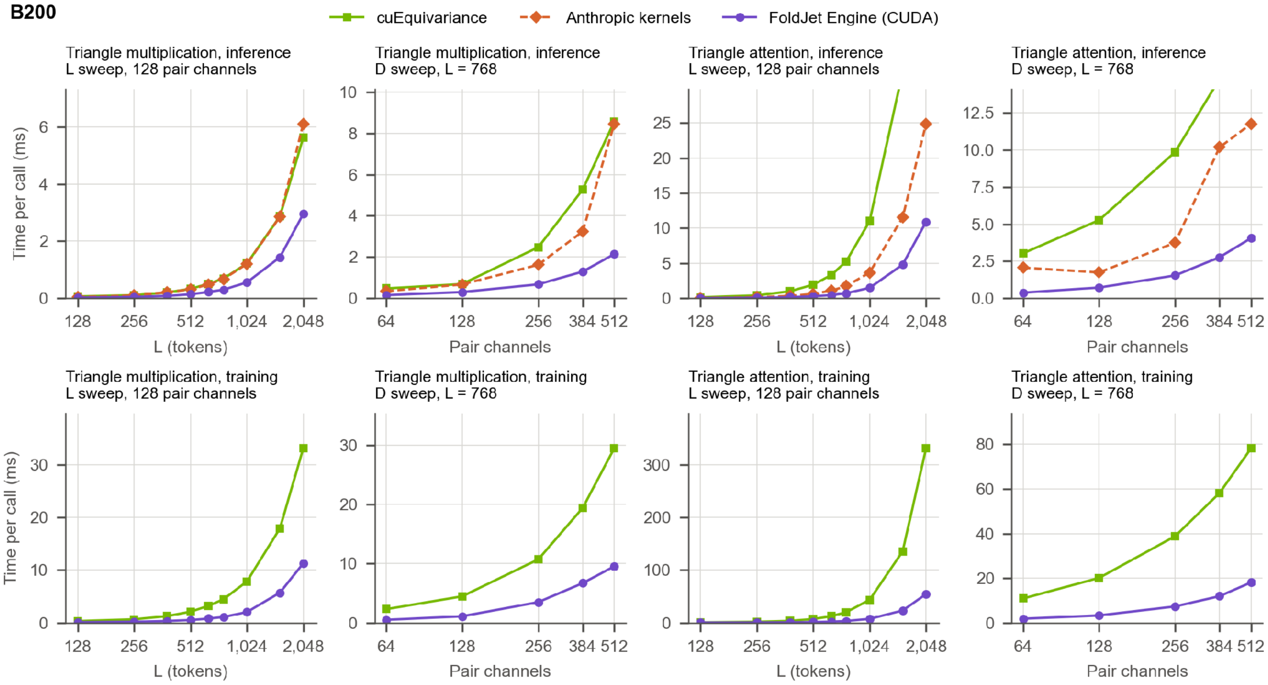


**Supplementary Figure 15. Triangle multiplication and triangle attention on a B200.** As Supplementary Fig. 12 on a B200 without FP8 sweeps.

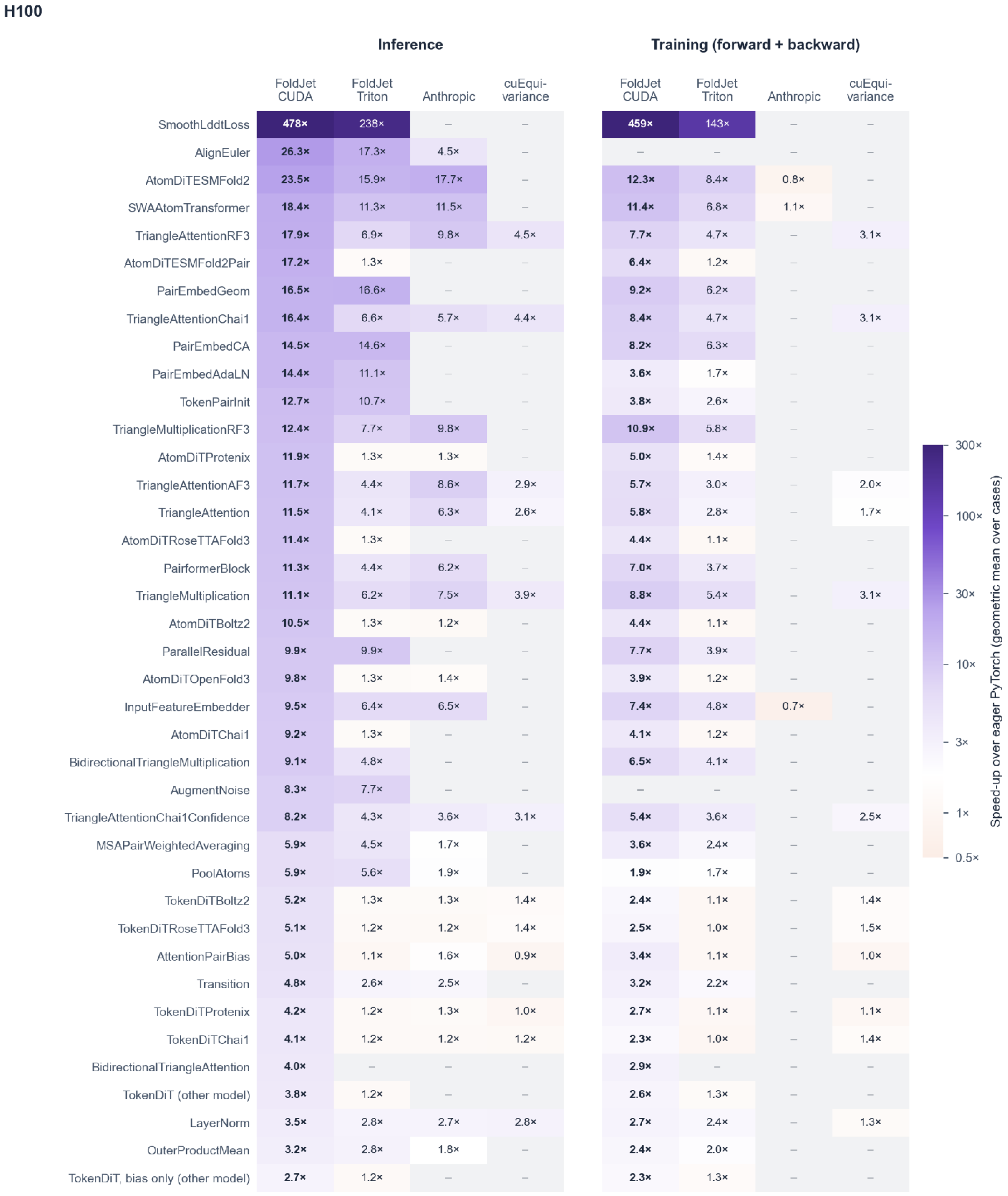

**H100**

| | Inference | | | | Training (forward + backward) | | | |
|---|---|---|---|---|---|---|---|---|
| | FoldJet CUDA | FoldJet Triton | Anthropic | cuEqui-variance | FoldJet CUDA | FoldJet Triton | Anthropic | cuEqui-variance |
| SmoothLddtLoss | **478×** | 238× | – | – | **459×** | 143× | – | – |
| AlignEuler | **26.3×** | 17.3× | 4.5× | – | – | – | – | – |
| AtomDiTESMFold2 | **23.5×** | 15.9× | 17.7× | – | **12.3×** | 8.4× | 0.8× | – |
| SWAAtomTransformer | **18.4×** | 11.3× | 11.5× | – | **11.4×** | 6.8× | 1.1× | – |
| TriangleAttentionRF3 | **17.9×** | 6.9× | 9.8× | 4.5× | **7.7×** | 4.7× | – | 3.1× |
| AtomDiTESMFold2Pair | **17.2×** | 1.3× | – | – | **6.4×** | 1.2× | – | – |
| PairEmbedGeom | **16.5×** | 16.6× | – | – | **9.2×** | 6.2× | – | – |
| TriangleAttentionChai1 | **16.4×** | 6.6× | 5.7× | 4.4× | **8.4×** | 4.7× | – | 3.1× |
| PairEmbedCA | **14.5×** | 14.6× | – | – | **8.2×** | 6.3× | – | – |
| PairEmbedAdaLN | **14.4×** | 11.1× | – | – | **3.6×** | 1.7× | – | – |
| TokenPairInit | **12.7×** | 10.7× | – | – | **3.8×** | 2.6× | – | – |
| TriangleMultiplicationRF3 | **12.4×** | 7.7× | 9.8× | – | **10.9×** | 5.8× | – | – |
| AtomDiTProtenix | **11.9×** | 1.3× | 1.3× | – | **5.0×** | 1.4× | – | – |
| TriangleAttentionAF3 | **11.7×** | 4.4× | 8.6× | 2.9× | **5.7×** | 3.0× | – | 2.0× |
| TriangleAttention | **11.5×** | 4.1× | 6.3× | 2.6× | **5.8×** | 2.8× | – | 1.7× |
| AtomDiTRoseTTAFold3 | **11.4×** | 1.3× | – | – | **4.4×** | 1.1× | – | – |
| PairformerBlock | **11.3×** | 4.4× | 6.2× | – | **7.0×** | 3.7× | – | – |
| TriangleMultiplication | **11.1×** | 6.2× | 7.5× | 3.9× | **8.8×** | 5.4× | – | 3.1× |
| AtomDiTBoltz2 | **10.5×** | 1.3× | 1.2× | – | **4.4×** | 1.1× | – | – |
| ParallelResidual | **9.9×** | 9.9× | – | – | **7.7×** | 3.9× | – | – |
| AtomDiTOpenFold3 | **9.8×** | 1.3× | 1.4× | – | **3.9×** | 1.2× | – | – |
| InputFeatureEmbedder | **9.5×** | 6.4× | 6.5× | – | **7.4×** | 4.8× | 0.7× | – |
| AtomDiTChai1 | **9.2×** | 1.3× | – | – | **4.1×** | 1.2× | – | – |
| BidirectionalTriangleMultiplication | **9.1×** | 4.8× | – | – | **6.5×** | 4.1× | – | – |
| AugmentNoise | **8.3×** | 7.7× | – | – | – | – | – | – |
| TriangleAttentionChai1Confidence | **8.2×** | 4.3× | 3.6× | 3.1× | **5.4×** | 3.6× | – | 2.5× |
| MSAPairWeightedAveraging | **5.9×** | 4.5× | 1.7× | – | **3.6×** | 2.4× | – | – |
| PoolAtoms | **5.9×** | 5.6× | 1.9× | – | **1.9×** | 1.7× | – | – |
| TokenDiTBoltz2 | **5.2×** | 1.3× | 1.3× | 1.4× | **2.4×** | 1.1× | – | 1.4× |
| TokenDiTRoseTTAFold3 | **5.1×** | 1.2× | 1.2× | 1.4× | **2.5×** | 1.0× | – | 1.5× |
| AttentionPairBias | **5.0×** | 1.1× | 1.6× | 0.9× | **3.4×** | 1.1× | – | 1.0× |
| Transition | **4.8×** | 2.6× | 2.5× | – | **3.2×** | 2.2× | – | – |
| TokenDiTProtenix | **4.2×** | 1.2× | 1.3× | 1.0× | **2.7×** | 1.1× | – | 1.1× |
| TokenDiTChai1 | **4.1×** | 1.2× | 1.2× | 1.2× | **2.3×** | 1.0× | – | 1.4× |
| BidirectionalTriangleAttention | **4.0×** | – | – | – | **2.9×** | – | – | – |
| TokenDiT (other model) | **3.8×** | 1.2× | – | – | **2.6×** | 1.3× | – | – |
| LayerNorm | **3.5×** | 2.8× | 2.7× | 2.8× | **2.7×** | 2.4× | – | 1.3× |
| OuterProductMean | **3.2×** | 2.8× | 1.8× | – | **2.4×** | 2.0× | – | – |
| TokenDiT, bias only (other model) | **2.7×** | 1.2× | – | – | **2.3×** | 1.3× | – | – |



**Supplementary Figure 16. Speed of every operation type on an H100.** Speed-up of each backend over eager PyTorch as a geometric mean over the test cases of each operation type, in inference on the left and training on the right. The other backends are compared with our CUDA kernels on the cases both ran, and a dash means that the backend does not provide the type. Anthropic's training LayerNorm has no value on the H100 because its just-in-time compilation failed in the environment of that run. The color shows the speed-up on a log scale. Besides the 22 types the models use, the rows include types kept for tests or other models.

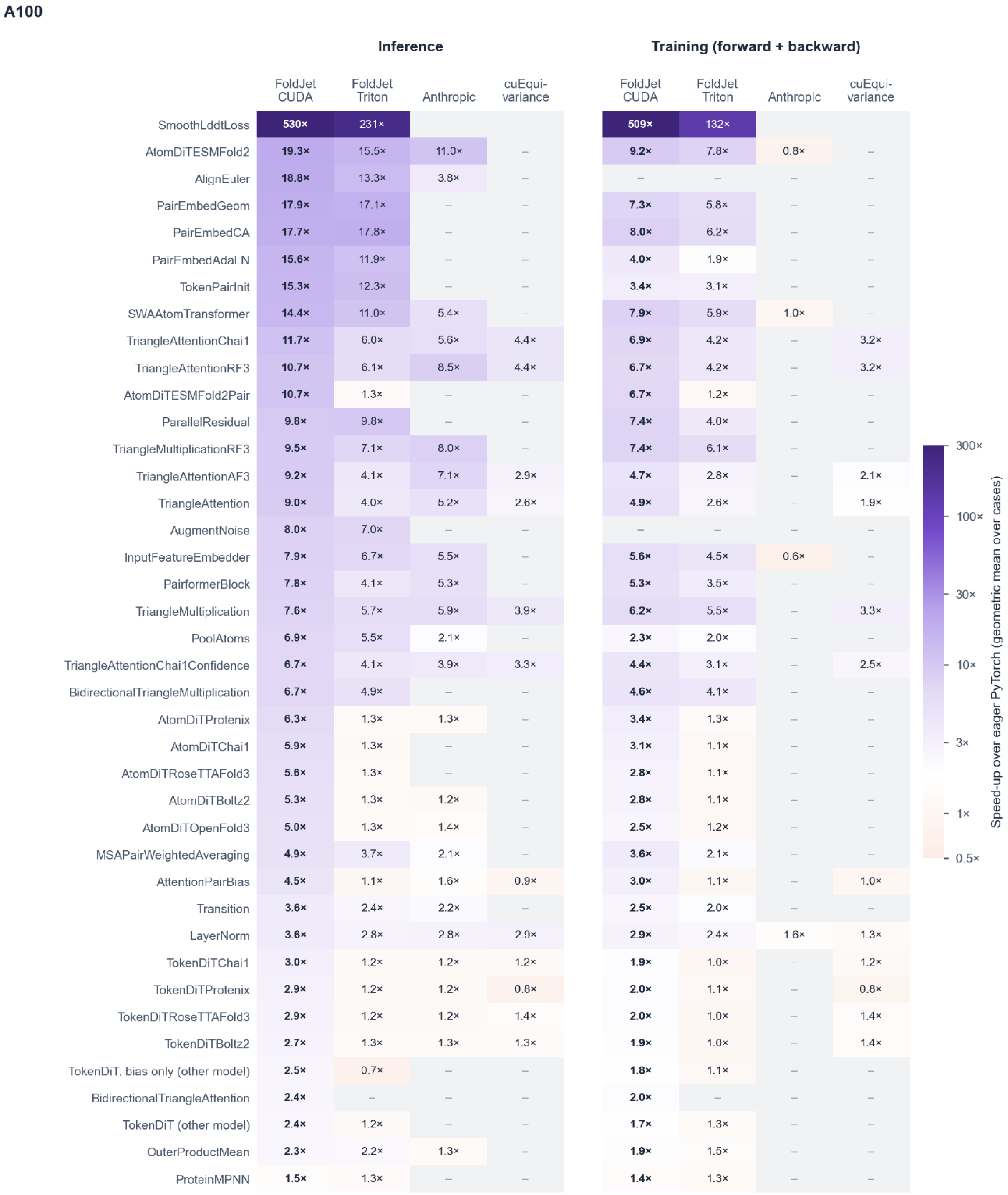

**A100**

| | Inference | | | | Training (forward + backward) | | | |
|---|---|---|---|---|---|---|---|---|
| | FoldJet CUDA | FoldJet Triton | Anthropic | cuEqui-variance | FoldJet CUDA | FoldJet Triton | Anthropic | cuEqui-variance |
| SmoothLddtLoss | **530×** | 231× | – | – | **509×** | 132× | – | – |
| AtomDiTESMFold2 | **19.3×** | 15.5× | 11.0× | – | **9.2×** | 7.8× | 0.8× | – |
| AlignEuler | **18.8×** | 13.3× | 3.8× | – | – | – | – | – |
| PairEmbedGeom | **17.9×** | 17.1× | – | – | **7.3×** | 5.8× | – | – |
| PairEmbedCA | **17.7×** | 17.8× | – | – | **8.0×** | 6.2× | – | – |
| PairEmbedAdaLN | **15.6×** | 11.9× | – | – | **4.0×** | 1.9× | – | – |
| TokenPairInit | **15.3×** | 12.3× | – | – | **3.4×** | 3.1× | – | – |
| SWAAtomTransformer | **14.4×** | 11.0× | 5.4× | – | **7.9×** | 5.9× | 1.0× | – |
| TriangleAttentionChai1 | **11.7×** | 6.0× | 5.6× | 4.4× | **6.9×** | 4.2× | – | 3.2× |
| TriangleAttentionRF3 | **10.7×** | 6.1× | 8.5× | 4.4× | **6.7×** | 4.2× | – | 3.2× |
| AtomDiTESMFold2Pair | **10.7×** | 1.3× | – | – | **6.7×** | 1.2× | – | – |
| ParallelResidual | **9.8×** | 9.8× | – | – | **7.4×** | 4.0× | – | – |
| TriangleMultiplicationRF3 | **9.5×** | 7.1× | 8.0× | – | **7.4×** | 6.1× | – | – |
| TriangleAttentionAF3 | **9.2×** | 4.1× | 7.1× | 2.9× | **4.7×** | 2.8× | – | 2.1× |
| TriangleAttention | **9.0×** | 4.0× | 5.2× | 2.6× | **4.9×** | 2.6× | – | 1.9× |
| AugmentNoise | **8.0×** | 7.0× | – | – | – | – | – | – |
| InputFeatureEmbedder | **7.9×** | 6.7× | 5.5× | – | **5.6×** | 4.5× | 0.6× | – |
| PairformerBlock | **7.8×** | 4.1× | 5.3× | – | **5.3×** | 3.5× | – | – |
| TriangleMultiplication | **7.6×** | 5.7× | 5.9× | 3.9× | **6.2×** | 5.5× | – | 3.3× |
| PoolAtoms | **6.9×** | 5.5× | 2.1× | – | **2.3×** | 2.0× | – | – |
| TriangleAttentionChai1Confidence | **6.7×** | 4.1× | 3.9× | 3.3× | **4.4×** | 3.1× | – | 2.5× |
| BidirectionalTriangleMultiplication | **6.7×** | 4.9× | – | – | **4.6×** | 4.1× | – | – |
| AtomDiTProtenix | **6.3×** | 1.3× | 1.3× | – | **3.4×** | 1.3× | – | – |
| AtomDiTChai1 | **5.9×** | 1.3× | – | – | **3.1×** | 1.1× | – | – |
| AtomDiTRoseTTAFold3 | **5.6×** | 1.3× | – | – | **2.8×** | 1.1× | – | – |
| AtomDiTBoltz2 | **5.3×** | 1.3× | 1.2× | – | **2.8×** | 1.1× | – | – |
| AtomDiTOpenFold3 | **5.0×** | 1.3× | 1.4× | – | **2.5×** | 1.2× | – | – |
| MSAPairWeightedAveraging | **4.9×** | 3.7× | 2.1× | – | **3.6×** | 2.1× | – | – |
| AttentionPairBias | **4.5×** | 1.1× | 1.6× | 0.9× | **3.0×** | 1.1× | – | 1.0× |
| Transition | **3.6×** | 2.4× | 2.2× | – | **2.5×** | 2.0× | – | – |
| LayerNorm | **3.6×** | 2.8× | 2.8× | 2.9× | **2.9×** | 2.4× | 1.6× | 1.3× |
| TokenDiTChai1 | **3.0×** | 1.2× | 1.2× | 1.2× | **1.9×** | 1.0× | – | 1.2× |
| TokenDiTProtenix | **2.9×** | 1.2× | 1.2× | 0.8× | **2.0×** | 1.1× | – | 0.8× |
| TokenDiTRoseTTAFold3 | **2.9×** | 1.2× | 1.2× | 1.4× | **2.0×** | 1.0× | – | 1.4× |
| TokenDiTBoltz2 | **2.7×** | 1.3× | 1.3× | 1.3× | **1.9×** | 1.0× | – | 1.4× |
| TokenDiT, bias only (other model) | **2.5×** | 0.7× | – | – | **1.8×** | 1.1× | – | – |
| BidirectionalTriangleAttention | **2.4×** | – | – | – | **2.0×** | – | – | – |
| TokenDiT (other model) | **2.4×** | 1.2× | – | – | **1.7×** | 1.3× | – | – |
| OuterProductMean | **2.3×** | 2.2× | 1.3× | – | **1.9×** | 1.5× | – | – |
| ProteinMPNN | **1.5×** | 1.3× | – | – | **1.4×** | 1.3× | – | – |



**Supplementary Figure 17. Speed of every operation type on an A100.** As Supplementary Fig. 16 on an A100.

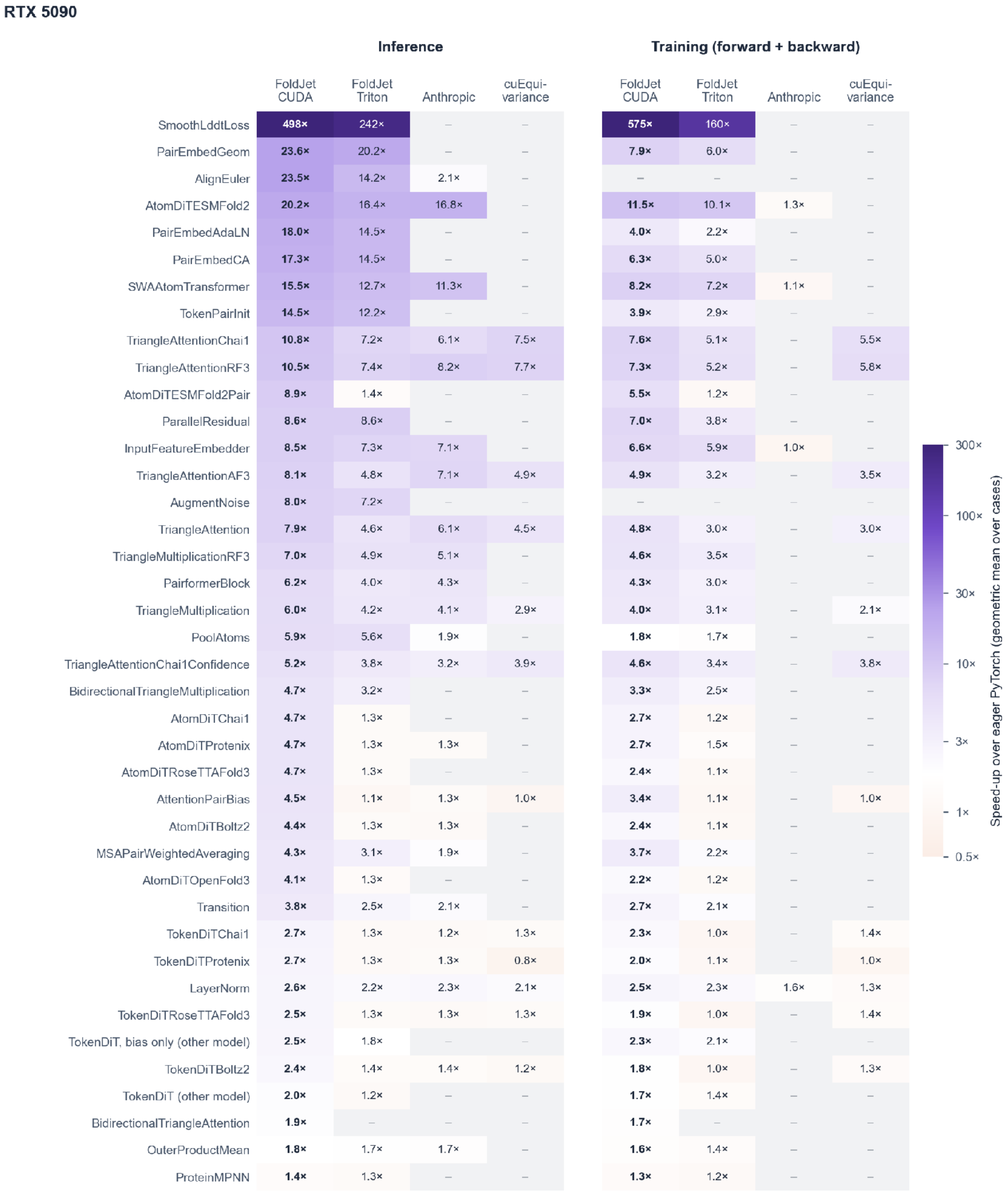

**RTX 5090**

| | Inference | | | | Training (forward + backward) | | | |
| --- | --- | --- | --- | --- | --- | --- | --- | --- |
| | FoldJet CUDA | FoldJet Triton | Anthropic | cuEqui-variance | FoldJet CUDA | FoldJet Triton | Anthropic | cuEqui-variance |
| SmoothLddtLoss | **498×** | 242× | – | – | **575×** | 160× | – | – |
| PairEmbedGeom | **23.6×** | 20.2× | – | – | **7.9×** | 6.0× | – | – |
| AlignEuler | **23.5×** | 14.2× | 2.1× | – | – | – | – | – |
| AtomDiTESMFold2 | **20.2×** | 16.4× | 16.8× | – | **11.5×** | 10.1× | 1.3× | – |
| PairEmbedAdaLN | **18.0×** | 14.5× | – | – | **4.0×** | 2.2× | – | – |
| PairEmbedCA | **17.3×** | 14.5× | – | – | **6.3×** | 5.0× | – | – |
| SWAAtomTransformer | **15.5×** | 12.7× | 11.3× | – | **8.2×** | 7.2× | 1.1× | – |
| TokenPairInit | **14.5×** | 12.2× | – | – | **3.9×** | 2.9× | – | – |
| TriangleAttentionChai1 | **10.8×** | 7.2× | 6.1× | 7.5× | **7.6×** | 5.1× | – | 5.5× |
| TriangleAttentionRF3 | **10.5×** | 7.4× | 8.2× | 7.7× | **7.3×** | 5.2× | – | 5.8× |
| AtomDiTESMFold2Pair | **8.9×** | 1.4× | – | – | **5.5×** | 1.2× | – | – |
| ParallelResidual | **8.6×** | 8.6× | – | – | **7.0×** | 3.8× | – | – |
| InputFeatureEmbedder | **8.5×** | 7.3× | 7.1× | – | **6.6×** | 5.9× | 1.0× | – |
| TriangleAttentionAF3 | **8.1×** | 4.8× | 7.1× | 4.9× | **4.9×** | 3.2× | – | 3.5× |
| AugmentNoise | **8.0×** | 7.2× | – | – | – | – | – | – |
| TriangleAttention | **7.9×** | 4.6× | 6.1× | 4.5× | **4.8×** | 3.0× | – | 3.0× |
| TriangleMultiplicationRF3 | **7.0×** | 4.9× | 5.1× | – | **4.6×** | 3.5× | – | – |
| PairformerBlock | **6.2×** | 4.0× | 4.3× | – | **4.3×** | 3.0× | – | – |
| TriangleMultiplication | **6.0×** | 4.2× | 4.1× | 2.9× | **4.0×** | 3.1× | – | 2.1× |
| PoolAtoms | **5.9×** | 5.6× | 1.9× | – | **1.8×** | 1.7× | – | – |
| TriangleAttentionChai1Confidence | **5.2×** | 3.8× | 3.2× | 3.9× | **4.6×** | 3.4× | – | 3.8× |
| BidirectionalTriangleMultiplication | **4.7×** | 3.2× | – | – | **3.3×** | 2.5× | – | – |
| AtomDiTChai1 | **4.7×** | 1.3× | – | – | **2.7×** | 1.2× | – | – |
| AtomDiTProtenix | **4.7×** | 1.3× | 1.3× | – | **2.7×** | 1.5× | – | – |
| AtomDiTRoseTTAFold3 | **4.7×** | 1.3× | – | – | **2.4×** | 1.1× | – | – |
| AttentionPairBias | **4.5×** | 1.1× | 1.3× | 1.0× | **3.4×** | 1.1× | – | 1.0× |
| AtomDiTBoltz2 | **4.4×** | 1.3× | 1.3× | – | **2.4×** | 1.1× | – | – |
| MSAPairWeightedAveraging | **4.3×** | 3.1× | 1.9× | – | **3.7×** | 2.2× | – | – |
| AtomDiTOpenFold3 | **4.1×** | 1.3× | – | – | **2.2×** | 1.2× | – | – |
| Transition | **3.8×** | 2.5× | 2.1× | – | **2.7×** | 2.1× | – | – |
| TokenDiTChai1 | **2.7×** | 1.3× | 1.2× | 1.3× | **2.3×** | 1.0× | – | 1.4× |
| TokenDiTProtenix | **2.7×** | 1.3× | 1.3× | 0.8× | **2.0×** | 1.1× | – | 1.0× |
| LayerNorm | **2.6×** | 2.2× | 2.3× | 2.1× | **2.5×** | 2.3× | 1.6× | 1.3× |
| TokenDiTRoseTTAFold3 | **2.5×** | 1.3× | 1.3× | 1.3× | **1.9×** | 1.0× | – | 1.4× |
| TokenDiT, bias only (other model) | **2.5×** | 1.8× | – | – | **2.3×** | 2.1× | – | – |
| TokenDiTBoltz2 | **2.4×** | 1.4× | 1.4× | 1.2× | **1.8×** | 1.0× | – | 1.3× |
| TokenDiT (other model) | **2.0×** | 1.2× | – | – | **1.7×** | 1.4× | – | – |
| BidirectionalTriangleAttention | **1.9×** | – | – | – | **1.7×** | – | – | – |
| OuterProductMean | **1.8×** | 1.7× | 1.7× | – | **1.6×** | 1.4× | – | – |
| ProteinMPNN | **1.4×** | 1.3× | – | – | **1.3×** | 1.2× | – | – |



**Supplementary Figure 18. Speed of every operation type on an RTX 5090.** As Supplementary Fig. 16 on an RTX 5090.

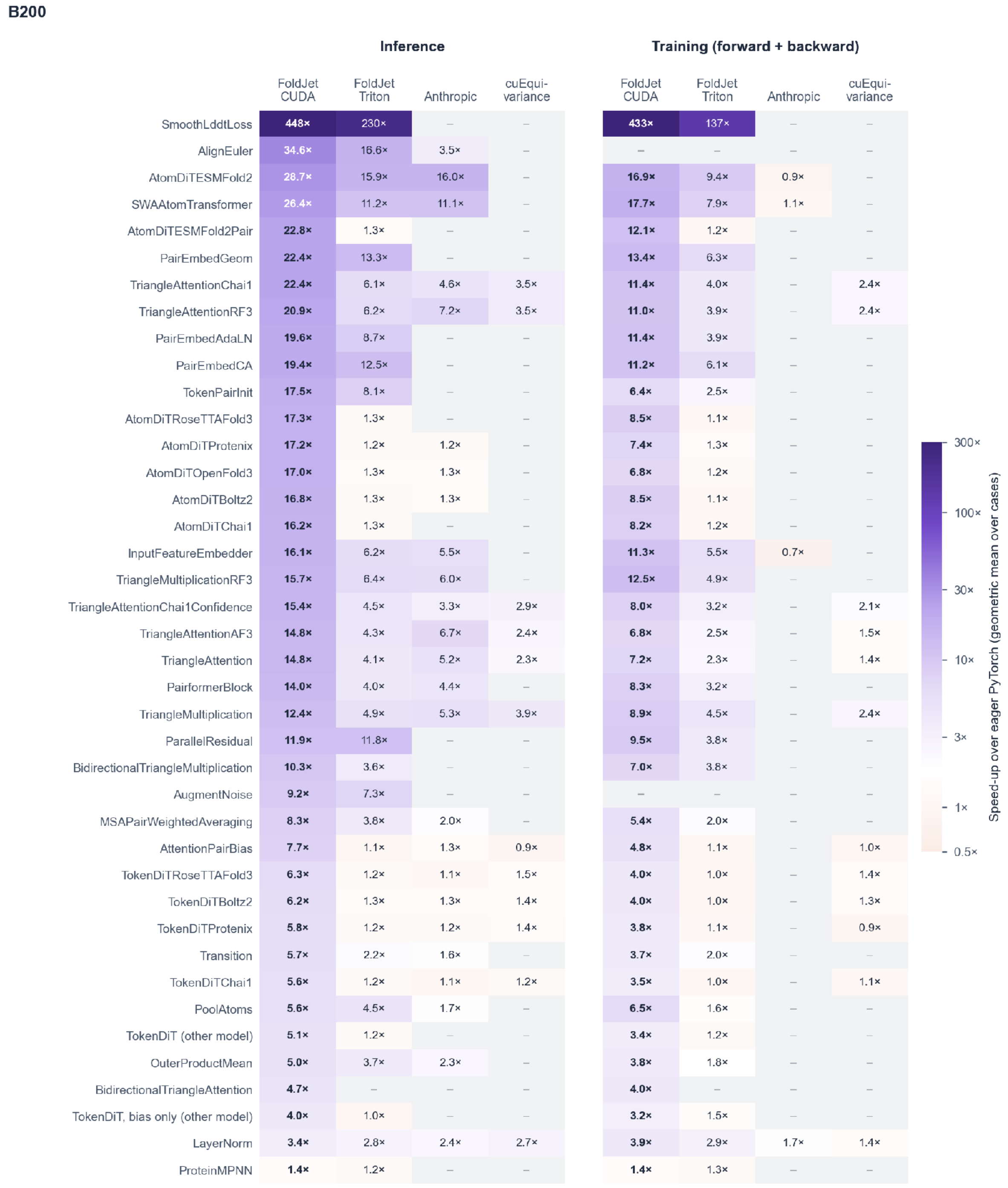



| | Inference | | | | Training (forward + backward) | | | |
|---|---|---|---|---|---|---|---|---|
| | FoldJet CUDA | FoldJet Triton | Anthropic | cuEqui-variance | FoldJet CUDA | FoldJet Triton | Anthropic | cuEqui-variance |
| SmoothLddtLoss | **448×** | 230× | – | – | **433×** | 137× | – | – |
| AlignEuler | **34.6×** | 16.6× | 3.5× | – | – | – | – | – |
| AtomDiTESMFold2 | **28.7×** | 15.9× | 16.0× | – | **16.9×** | 9.4× | 0.9× | – |
| SWAAtomTransformer | **26.4×** | 11.2× | 11.1× | – | **17.7×** | 7.9× | 1.1× | – |
| AtomDiTESMFold2Pair | **22.8×** | 1.3× | – | – | **12.1×** | 1.2× | – | – |
| PairEmbedGeom | **22.4×** | 13.3× | – | – | **13.4×** | 6.3× | – | – |
| TriangleAttentionChai1 | **22.4×** | 6.1× | 4.6× | 3.5× | **11.4×** | 4.0× | – | 2.4× |
| TriangleAttentionRF3 | **20.9×** | 6.2× | 7.2× | 3.5× | **11.0×** | 3.9× | – | 2.4× |
| PairEmbedAdaLN | **19.6×** | 8.7× | – | – | **11.4×** | 3.9× | – | – |
| PairEmbedCA | **19.4×** | 12.5× | – | – | **11.2×** | 6.1× | – | – |
| TokenPairInit | **17.5×** | 8.1× | – | – | **6.4×** | 2.5× | – | – |
| AtomDiTRoseTTAFold3 | **17.3×** | 1.3× | – | – | **8.5×** | 1.1× | – | – |
| AtomDiTProtenix | **17.2×** | 1.2× | 1.2× | – | **7.4×** | 1.3× | – | – |
| AtomDiTOpenFold3 | **17.0×** | 1.3× | 1.3× | – | **6.8×** | 1.2× | – | – |
| AtomDiTBoltz2 | **16.8×** | 1.3× | 1.3× | – | **8.5×** | 1.1× | – | – |
| AtomDiTChai1 | **16.2×** | 1.3× | – | – | **8.2×** | 1.2× | – | – |
| InputFeatureEmbedder | **16.1×** | 6.2× | 5.5× | – | **11.3×** | 5.5× | 0.7× | – |
| TriangleMultiplicationRF3 | **15.7×** | 6.4× | 6.0× | – | **12.5×** | 4.9× | – | – |
| TriangleAttentionChai1Confidence | **15.4×** | 4.5× | 3.3× | 2.9× | **8.0×** | 3.2× | – | 2.1× |
| TriangleAttentionAF3 | **14.8×** | 4.3× | 6.7× | 2.4× | **6.8×** | 2.5× | – | 1.5× |
| TriangleAttention | **14.8×** | 4.1× | 5.2× | 2.3× | **7.2×** | 2.3× | – | 1.4× |
| PairformerBlock | **14.0×** | 4.0× | 4.4× | – | **8.3×** | 3.2× | – | – |
| TriangleMultiplication | **12.4×** | 4.9× | 5.3× | 3.9× | **8.9×** | 4.5× | – | 2.4× |
| ParallelResidual | **11.9×** | 11.8× | – | – | **9.5×** | 3.8× | – | – |
| BidirectionalTriangleMultiplication | **10.3×** | 3.6× | – | – | **7.0×** | 3.8× | – | – |
| AugmentNoise | **9.2×** | 7.3× | – | – | – | – | – | – |
| MSAPairWeightedAveraging | **8.3×** | 3.8× | 2.0× | – | **5.4×** | 2.0× | – | – |
| AttentionPairBias | **7.7×** | 1.1× | 1.3× | 0.9× | **4.8×** | 1.1× | – | 1.0× |
| TokenDiTRoseTTAFold3 | **6.3×** | 1.2× | 1.1× | 1.5× | **4.0×** | 1.0× | – | 1.4× |
| TokenDiTBoltz2 | **6.2×** | 1.3× | 1.3× | 1.4× | **4.0×** | 1.0× | – | 1.3× |
| TokenDiTProtenix | **5.8×** | 1.2× | 1.2× | 1.4× | **3.8×** | 1.1× | – | 0.9× |
| Transition | **5.7×** | 2.2× | 1.6× | – | **3.7×** | 2.0× | – | – |
| TokenDiTChai1 | **5.6×** | 1.2× | 1.1× | 1.2× | **3.5×** | 1.0× | – | 1.1× |
| PoolAtoms | **5.6×** | 4.5× | 1.7× | – | **6.5×** | 1.6× | – | – |
| TokenDiT (other model) | **5.1×** | 1.2× | – | – | **3.4×** | 1.2× | – | – |
| OuterProductMean | **5.0×** | 3.7× | 2.3× | – | **3.8×** | 1.8× | – | – |
| BidirectionalTriangleAttention | **4.7×** | – | – | – | **4.0×** | – | – | – |
| TokenDiT, bias only (other model) | **4.0×** | 1.0× | – | – | **3.2×** | 1.5× | – | – |
| LayerNorm | **3.4×** | 2.8× | 2.4× | 2.7× | **3.9×** | 2.9× | 1.7× | 1.4× |
| ProteinMPNN | **1.4×** | 1.2× | – | – | **1.4×** | 1.3× | – | – |

**Supplementary Figure 19. Speed of every operation type on a B200.** As Supplementary Fig. 16 on a B200.

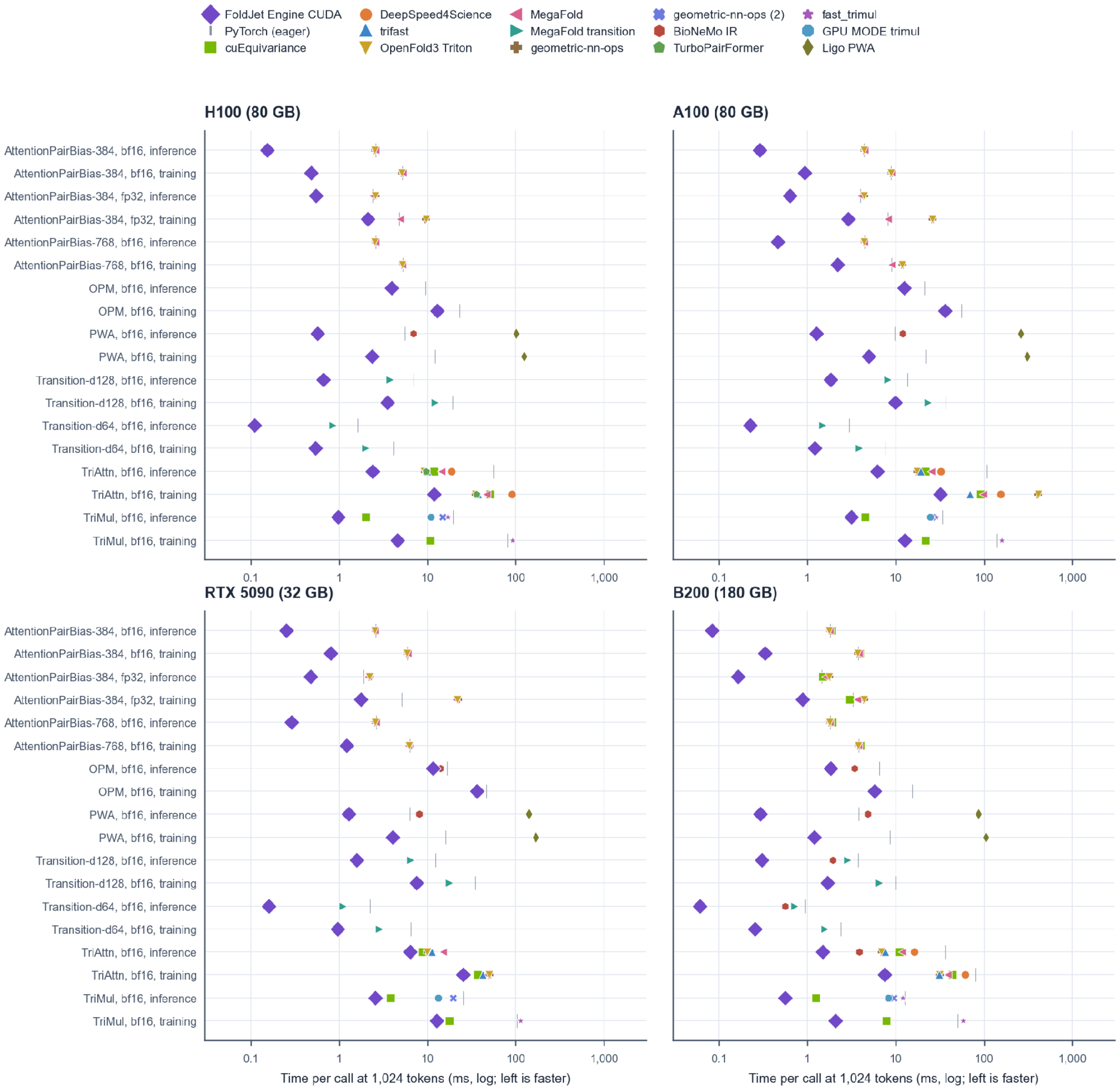


**Supplementary Figure 20. Other public implementations.** Time per call at 1,024 tokens and the settings of AlphaFold3 on a log axis for each GPU, operation and mode. Supplementary Table 6 lists the implementations and Supplementary Data 1 gives all lengths. DeepSpeed4Science cannot run in a CUDA graph, so its times are eager (Methods). In the labels TriAttn, TriMul, PWA and OPM stand for triangle attention, triangle multiplication, MSA pair-weighted averaging and outer product mean. The suffixes -384 and -768 give the single channels, and d64 and d128 give the pair channels.

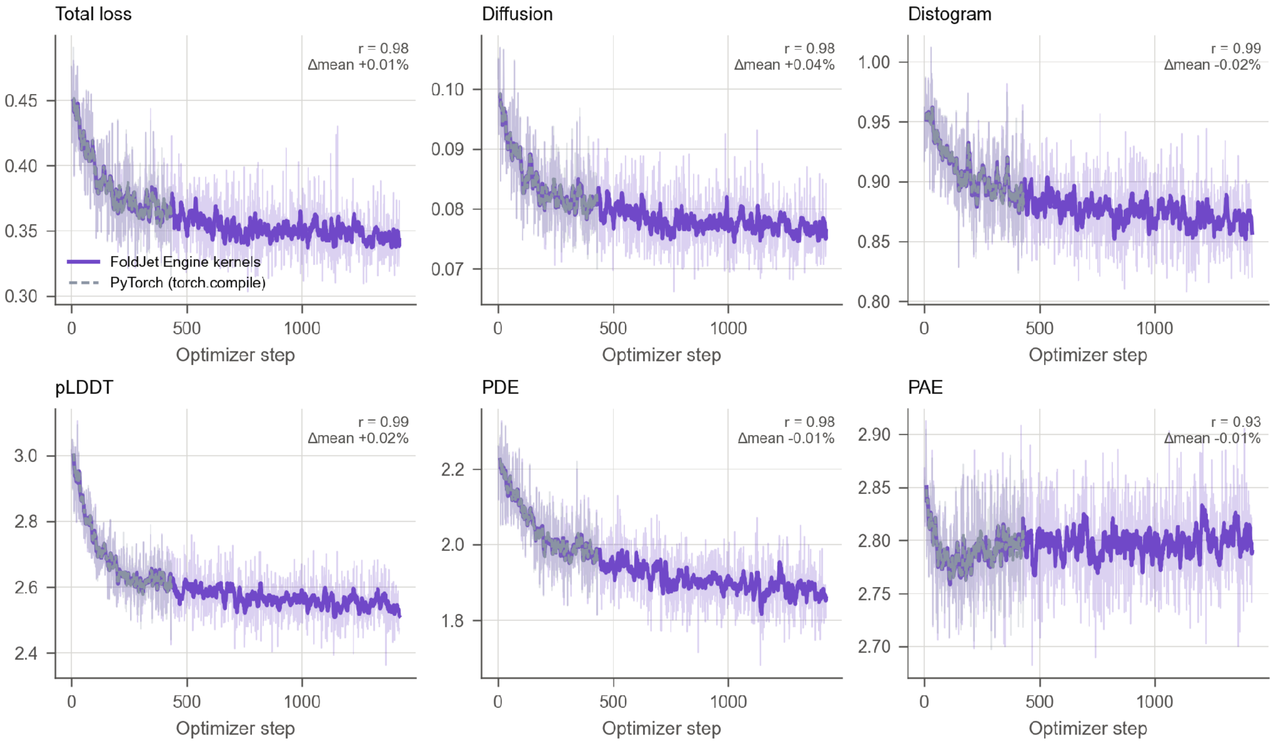



**Supplementary Figure 21. Loss trajectories during Protenix v1 fine-tuning.** Total loss and five component losses by optimizer step for Fig. 2e. The Pearson correlation and relative difference in means in each panel refer to the 433 steps shared by both runs.

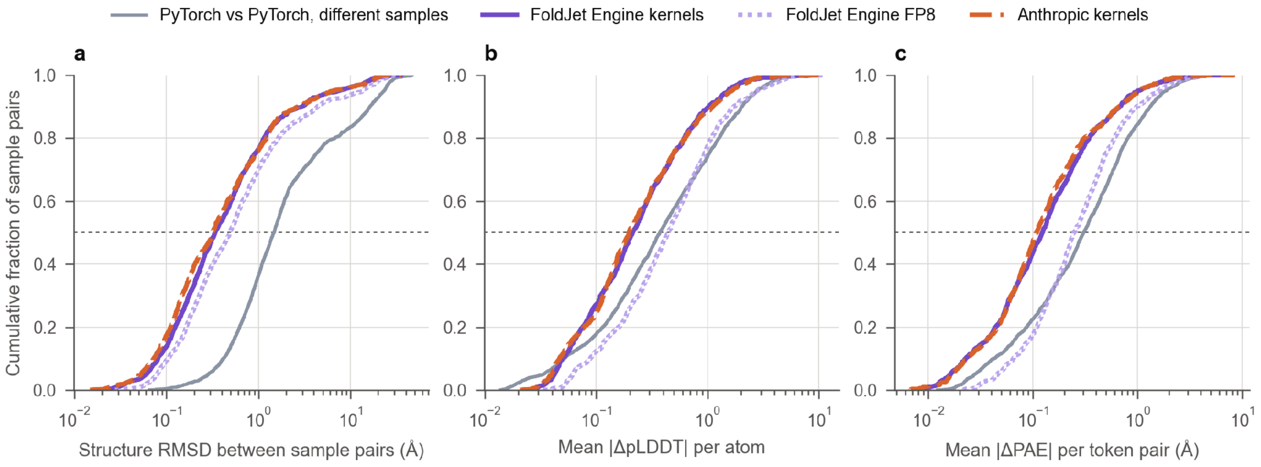



**Supplementary Figure 22. One-to-one comparison of all sample pairs.** Cumulative distributions of the Cα or C1′ RMSD in **a**, the pLDDT difference per atom in **b** and the PAE difference per token pair in **c** between each sample and the PyTorch sample with the same seed. Grey lines compare independent PyTorch samples. The samples of Anthropic's kernels come from a separate run (Methods).

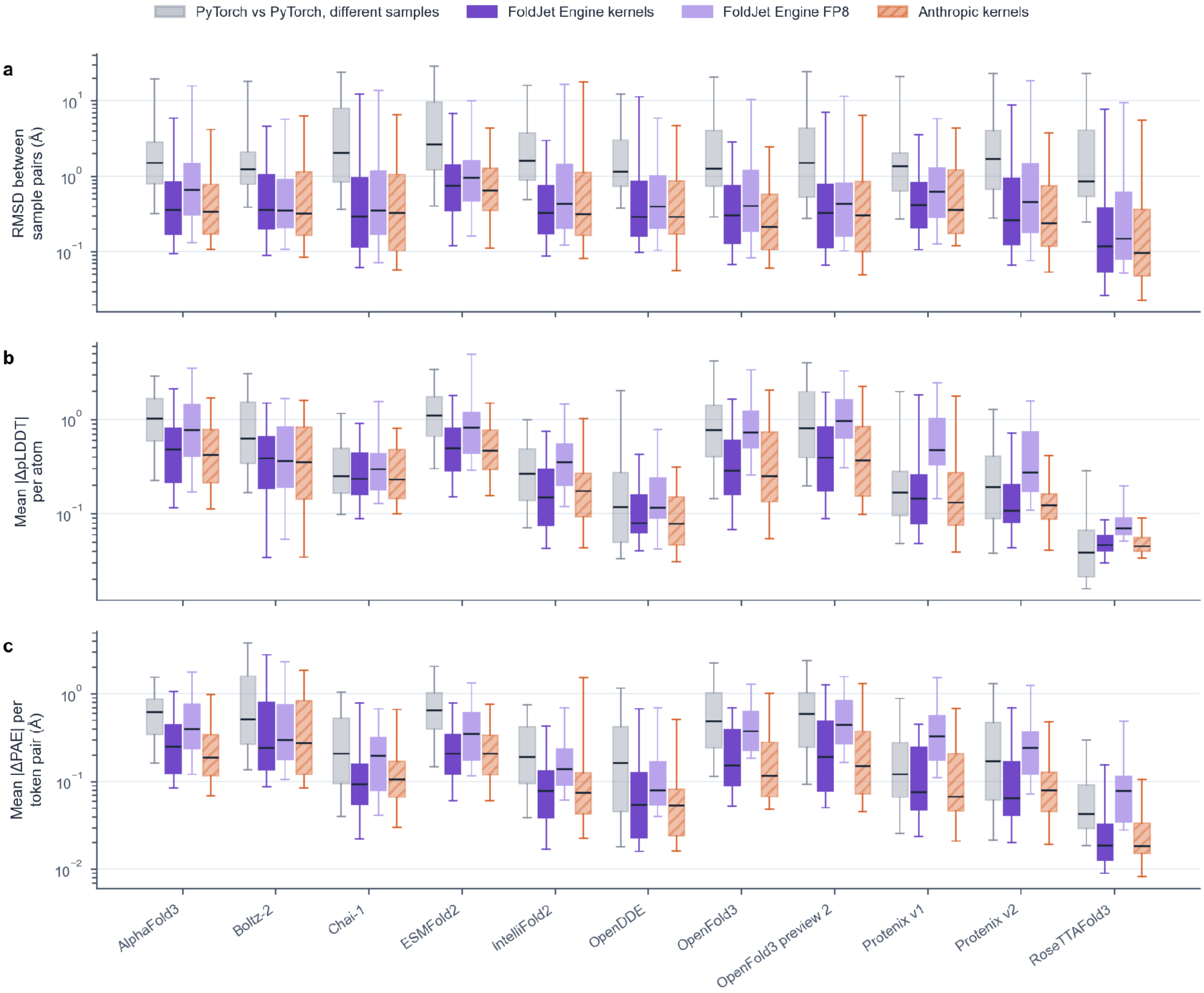


**Supplementary Figure 23. One-to-one comparison by model.** The quantities of Supplementary Fig. 22 grouped by model. Boxes show quartiles with medians and whiskers at the 5th and 95th percentiles.

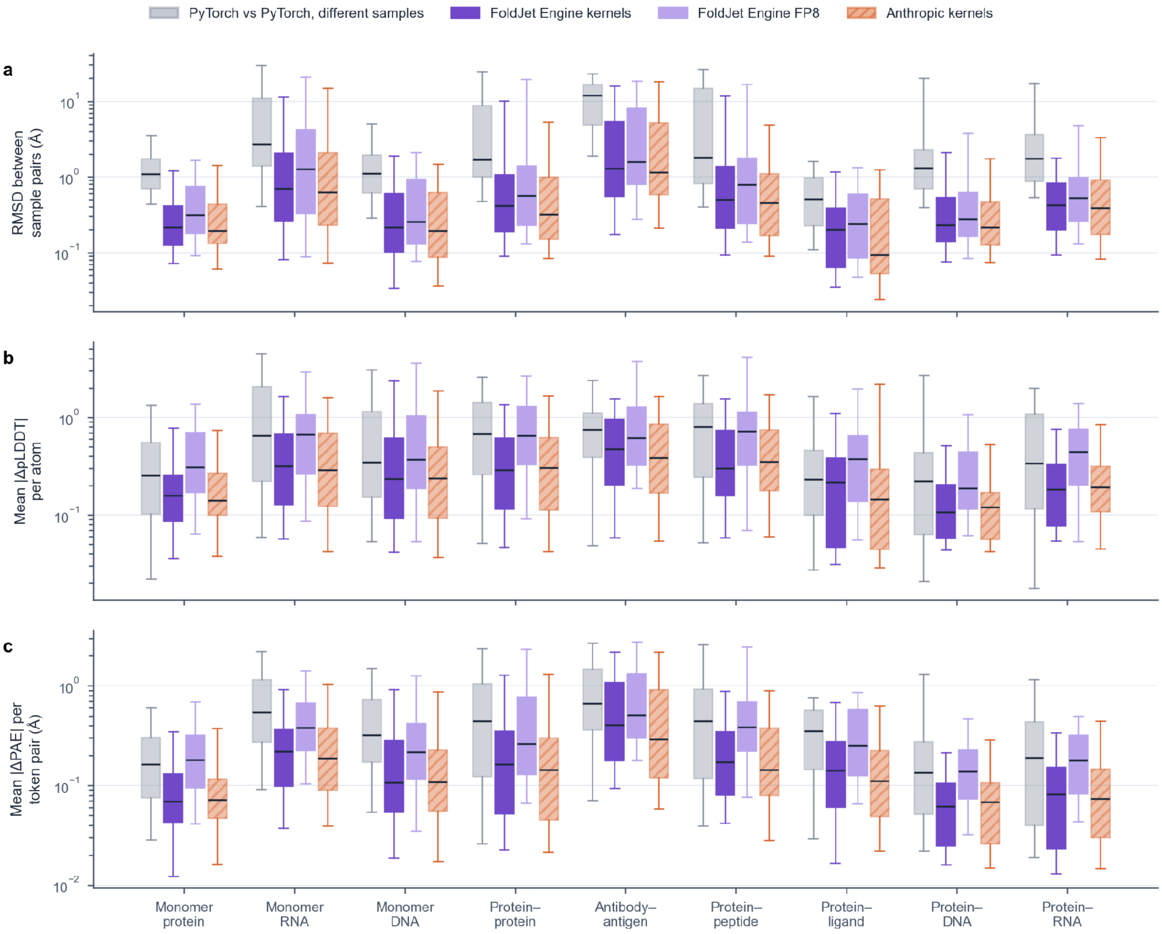


**Supplementary Figure 24. One-to-one comparison by FoldBench task.** As Supplementary Fig. 23 grouped by FoldBench task.

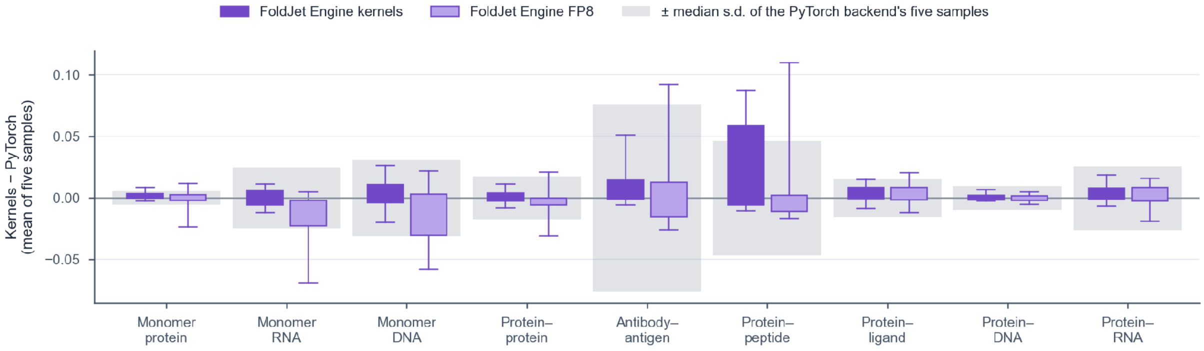


**Supplementary Figure 25. Scores against the experimental structures by FoldBench task.** Change in the five-sample mean score against the experimental structure with our kernels or FP8 relative to PyTorch in each FoldBench task. The grey band shows the median standard deviation of the five PyTorch samples. Monomers are scored by lDDT, interfaces by DockQ and ligands by lDDT-PLI.

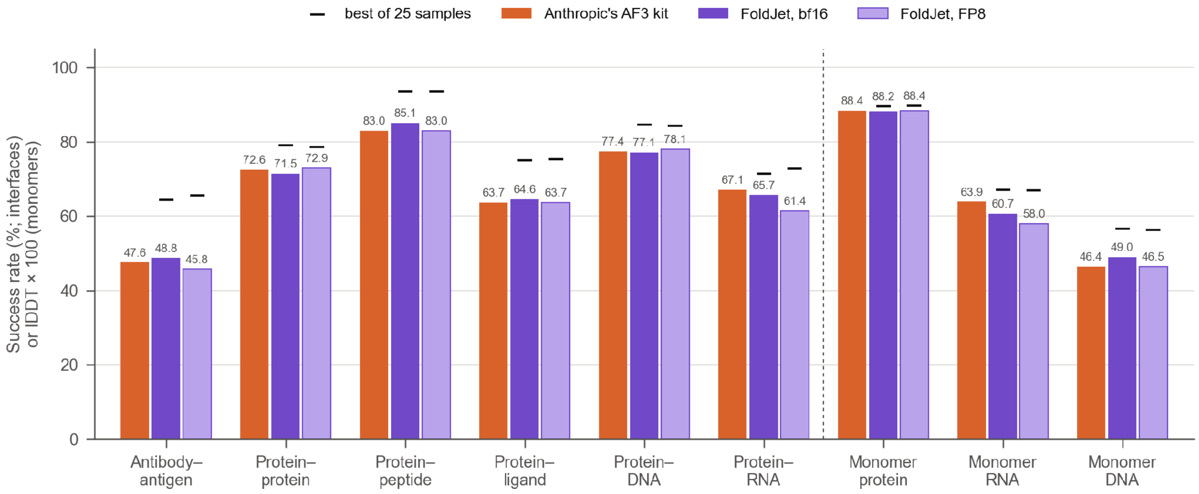


**Supplementary Figure 26. Top-ranked predictions on FoldBench.** Bars give interface success rates (%) or mean monomer lDDT (0–100). Black ticks on the FoldJet bf16 and FP8 bars give the best-of-25 scores. An interface succeeds at DockQ $\geq 0.23$ and a ligand at RMSD $< 2$ Å with lDDT-PLI $> 0.8$. The dotted line separates interfaces and monomers. Supplementary Table 11 gives the paired intervals. FoldJet used the confidence-head score alone for target 8g88 (Supplementary Note 3).

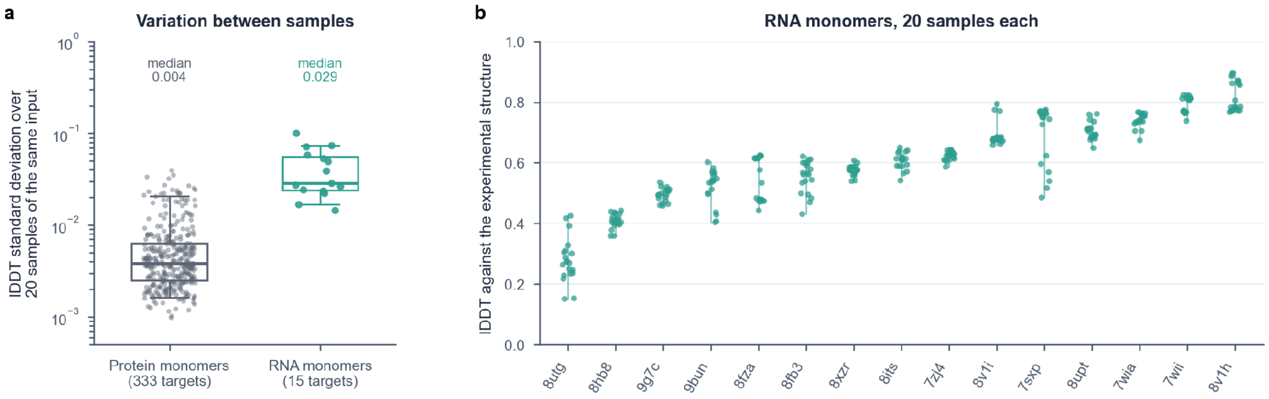


**Supplementary Figure 27. Variation between AlphaFold3 samples of the same input.** AlphaFold3 with the PyTorch backend on the FoldBench monomers. Each target has one input, one MSA and one trunk run. Its 20 samples differ only in the noise of the diffusion. **a**, Standard deviation of lDDT against the experimental structure over the 20 samples of each target. Boxes show quartiles with medians and whiskers at the 5th and 95th percentiles. **b**, lDDT of the 20 samples of each RNA monomer, with targets ordered by their mean.

### Supplementary Tables

**Supplementary Table 1. Whole-model timings on an H100.** Seconds per forward pass for n copies of 5I28 with 128n tokens. Each cell lists the Anthropic kit and FoldJet with bf16 and with FP8 separated by slashes. An asterisk marks the big mode of the Anthropic kit, and Supplementary Figs. 3 and 4 plot the times and ratios. The FoldJet times of OpenFold3 preview 2 are those of OpenFold3, which FoldJet runs with the same code.

| Model (kit) | n = 1 | n = 2 | n = 4 | n = 8 | n = 12 | n = 16 |
| --- | ---: | ---: | ---: | ---: | ---: | ---: |
| Chai-1 | 3.63 / 0.34 / 0.33 | 3.64 / 0.63 / 0.61 | 7.70 / 1.70 / 1.62 | 20.47 / 6.14 / 5.70 | 40.38 / 15.12 / 13.60 | 67.64 / 29.62 / 26.14 |
| OpenDDE | 4.22 / 0.59 / 0.57 | 3.73 / 1.22 / 1.14 | 6.95 / 3.45 / 3.18 | 23.68 / 12.85 / 11.40 | 58.97 / 31.78 / 27.56 | 482.83* / 62.94 / 53.23 |
| RoseTTAFold3 | 2.17 / 0.42 / 0.42 | 3.33 / 0.64 / 0.63 | 4.20 / 1.34 / 1.24 | 9.11 / 3.85 / 3.34 | 17.48 / 9.28 / 7.79 | 30.04 / 17.07 / 13.61 |
| Protenix v1 | 1.14 / 0.35 / 0.34 | 1.34 / 0.55 / 0.53 | 2.14 / 1.21 / 1.11 | 6.44 / 3.65 / 3.17 | 14.80 / 8.63 / 7.19 | 32.39 / 16.37 / 13.19 |
| AlphaFold3 (JAX kit) | 1.04 / 0.39 / 0.38 | 1.57 / 0.60 / 0.57 | 2.89 / 1.26 / 1.15 | 7.36 / 3.77 / 3.21 | 15.03 / 8.90 / 7.23 | 27.12 / 16.85 / 13.08 |
| AlphaFold3 (PyTorch kit) | 1.01 / 0.39 / 0.38 | 1.18 / 0.60 / 0.57 | 1.94 / 1.26 / 1.15 | 5.38 / 3.77 / 3.21 | 11.71 / 8.90 / 7.23 | 21.98 / 16.85 / 13.08 |
| OpenFold3 | 0.88 / 0.39 / 0.38 | 1.17 / 0.59 / 0.58 | 2.25 / 1.26 / 1.16 | 6.11 / 3.78 / 3.24 | 13.18 / 8.91 / 7.33 | 24.22 / 16.88 / 13.31 |
| Boltz-2 | 0.69 / 0.39 / 0.39 | 1.21 / 0.67 / 0.62 | 2.72 / 1.47 / 1.37 | 8.21 / 4.67 / 4.32 | 17.96 / 11.24 / 10.37 | 33.72* / 21.64 / 19.94 |
| Protenix v2 | 0.66 / 0.39 / 0.38 | 1.03 / 0.69 / 0.66 | 2.30 / 1.77 / 1.66 | 7.64 / 6.25 / 5.48 | 17.86 / 15.26 / 13.04 | 39.38 / 31.01 / 25.93 |
| IntelliFold2 | 1.50 / 0.59 / 0.57 | 3.72 / 1.30 / 1.18 | 12.36 / 4.00 / 3.58 | 57.73 / 15.60 / 13.98 | failed / 38.24 / 34.15 | failed / 71.27 / 63.47 |
| ESMFold2 | 0.31 / 0.19 / 0.18 | 0.56 / 0.35 / 0.32 | 1.27 / 0.86 / 0.76 | 3.94 / 2.87 / 2.42 | 9.38 / 6.63 / 5.50 | failed / 12.72 / 10.30 |
| ESMFold2-Fast | 0.28 / 0.17 / 0.16 | 0.48 / 0.27 / 0.26 | 1.00 / 0.61 / 0.55 | 2.78 / 1.83 / 1.59 | 6.70 / 4.17 / 3.56 | failed / 8.04 / 6.56 |
| OpenFold3 preview 2 | 0.87 / 0.39 / 0.38 | 1.15 / 0.59 / 0.58 | 2.18 / 1.26 / 1.16 | 5.89 / 3.78 / 3.24 | 12.82 / 8.91 / 7.33 | 23.69 / 16.88 / 13.31 |

**Supplementary Table 2. The 27 FoldBench targets.** The assemblies at the 10th, 50th and 90th percentile of token count in each task.

| Task | Size | Assembly | Tokens |
| --- | --- | --- | ---: |
| Antibody–antigen | small | 8hxq | 358 |
| Antibody–antigen | medium | 8ts0 | 658 |
| Antibody–antigen | large | 8b7h | 1,170 |
| Protein–DNA | small | 8e4h | 138 |
| Protein–DNA | medium | 8vfj | 392 |
| Protein–DNA | large | 7uyn | 992 |
| Protein–ligand | small | 7fxw | 173 |
| Protein–ligand | medium | 8avq | 400 |
| Protein–ligand | large | 7wvs | 1,064 |
| Protein–peptide | small | 7udj | 204 |
| Protein–peptide | medium | 8i89 | 628 |
| Protein–peptide | large | 8xgu | 1,487 |
| Protein–protein | small | 8gjg | 199 |
| Protein–protein | medium | 9gsq | 450 |
| Protein–protein | large | 8b3w | 1,188 |
| Protein–RNA | small | 7yew | 169 |
| Protein–RNA | medium | 8vm8 | 540 |
| Protein–RNA | large | 8j62 | 2,008 |
| Monomer DNA | small | 8gzl | 28 |
| Monomer DNA | medium | 8fi1 | 78 |
| Monomer DNA | large | 8d79 | 88 |
| Monomer protein | small | 9bks | 107 |
| Monomer protein | medium | 8dhj | 268 |
| Monomer protein | large | 8upi | 539 |
| Monomer RNA | small | 7sxp | 35 |
| Monomer RNA | medium | 7wii | 99 |
| Monomer RNA | large | 9g7c | 224 |

**Supplementary Table 3. Targets completed per model and backend.** Number of the 27 FoldBench targets completed on the H100 in the eager runs that give the samples of Fig. 2a–c and the times of Supplementary Data 2. Our kernels completed all 297 model–target pairs and the PyTorch backend 245, whose other 52 runs ran out of memory on the largest assemblies. On the A100 the two backends completed 297 and 245 pairs and on the RTX 5090 233 and 178 of the 243 pairs of the nine models run there. ESMFold2 and OpenFold3 preview 2 were not part of these eager runs on the RTX 5090, but the compiled FP8 runs of Supplementary Table 4 include OpenFold3 preview 2. RoseTTAFold3 ran without templates as in its release. Every paired comparison uses only the targets that both backends completed. The largest assemblies that the PyTorch backend could not run are part of the comparison with the Anthropic kit on the whole FoldBench (Supplementary Fig. 26, Supplementary Table 11).

| Model | FoldJet Engine kernels | PyTorch backend |
| --- | ---: | ---: |
| AlphaFold3 | 27 | 23 |
| Boltz-2 | 27 | 23 |
| Chai-1 | 27 | 22 |
| ESMFold2 | 27 | 27 |
| IntelliFold2 | 27 | 21 |
| OpenDDE | 27 | 16 |
| OpenFold3 | 27 | 23 |
| OpenFold3 preview 2 | 27 | 23 |
| Protenix v1 | 27 | 23 |
| Protenix v2 | 27 | 21 |
| RoseTTAFold3 | 27 | 23 |

**Supplementary Table 4. The FP8 path in whole models on three GPUs.** FP8 time divided by bf16 time for 5I28 at 128 and 2,048 tokens and for the total over the 27 FoldBench targets, excluding targets that ran out of GPU memory in either precision (mostly on the 32 GB RTX 5090), together with the mean change in score with FP8 and its 95% bootstrap interval. All runs use torch.compile and CUDA graphs.

| GPU | FP8/bf16 at 128 tokens, all models | FP8/bf16 at 2,048 tokens | Models at 2,048 tokens | FP8/bf16 over 27 targets | Models over 27 targets | Monomer lDDT change, 95% interval, evaluations | Interface DockQ change, 95% interval, evaluations | Ligand lDDT-PLI change, 95% interval, evaluations |
| --- | ---: | ---: | ---: | ---: | ---: | ---: | ---: | ---: |
| H100 | 0.94–1.00 | 0.78–0.92 | 11 | 0.84–0.94 | 11 | −0.009, −0.013 to −0.005, 99 | −0.001, −0.009 to +0.011, 194 | −0.001, −0.004 to +0.002, 44 |
| RTX 5090 | 0.85–0.97 | 0.84–0.92 | 5 | 0.85–0.97 | 10 | −0.006, −0.010 to −0.001, 87 | +0.005, −0.005 to +0.019, 111 | −0.003, −0.006 to +0.000, 32 |
| B200 | 0.98–1.08 | 0.80–0.97 | 11 | 0.91–1.05 | 11 | +0.006, −0.003 to +0.020, 99 | +0.000, −0.006 to +0.008, 198 | −0.001, −0.004 to +0.003, 44 |

**Supplementary Table 5. Roofline measurements on an H100.** The values plotted in Supplementary Fig. 10. They are kernel time, memory traffic, floating-point work and achieved throughput. The last is also given as a fraction of the peak compute and bandwidth of the H100.

| Operation | Tokens | Backend | Time (ms) | DRAM traffic (GB) | Work (GFLOP) | FLOP per byte | TFLOP/s | % of compute peak | % of bandwidth peak |
| --- | ---: | --- | ---: | ---: | ---: | ---: | ---: | ---: | ---: |
| Triangle multiplication | 512 | FoldJet Engine | 0.24 | 0.55 | 86 | 157 | 353 | 36% | 67% |
| Triangle multiplication | 512 | PyTorch (eager) | 3.10 | 4.62 | 86 | 19 | 28 | 3% | 44% |
| Triangle multiplication | 1,024 | FoldJet Engine | 0.95 | 2.39 | 481 | 202 | 504 | 51% | 75% |
| Triangle multiplication | 1,024 | PyTorch (eager) | 19.46 | 33.63 | 481 | 14 | 25 | 2% | 52% |
| Triangle multiplication | 2,048 | FoldJet Engine | 5.13 | 10.99 | 3,024 | 275 | 589 | 60% | 64% |
| Triangle multiplication | 2,048 | PyTorch (eager) | 80.18 | 135.74 | 3,024 | 22 | 38 | 4% | 51% |
| Triangle attention | 512 | FoldJet Engine | 0.44 | 0.69 | 112 | 162 | 254 | 26% | 47% |
| Triangle attention | 512 | PyTorch (eager) | 7.93 | 17.50 | 112 | 6 | 14 | 1% | 66% |
| Triangle attention | 1,024 | FoldJet Engine | 2.35 | 2.94 | 723 | 246 | 307 | 31% | 37% |
| Triangle attention | 1,024 | PyTorch (eager) | 55.95 | 131.06 | 723 | 6 | 13 | 1% | 70% |
| Triangle attention | 2,048 | FoldJet Engine | 15.06 | 16.99 | 5,090 | 300 | 338 | 34% | 34% |
| Triangle attention | 2,048 | PyTorch (eager) | out of memory | | | | | | |

**Supplementary Table 6. Implementations in the operation benchmarks.** Rows list each third-party implementation together with its repository, version or revision and license; the operations benchmarked for each implementation are shown in Supplementary Fig. 20 and Supplementary Data 1. The twelve additional implementations in Supplementary Fig. 20 include two apiece from MegaFold and geometric-nn-ops. The Ligo entry notes that its accumulators were zero-initialized.

| Implementation | Repository | Version or revision | License |
| --- | --- | --- | --- |
| Anthropic's kernels and kits | github.com/anthropics/uplifting-biomolecular-modeling | git f4f62fa6 | Apache-2.0 |
| NVIDIA cuEquivariance | PyPI cuequivariance, cuequivariance-torch | 0.12.0 | Apache-2.0 for the Python packages, NVIDIA license for the kernel package |
| DeepSpeed4Science EvoformerAttention | github.com/deepspeedai/DeepSpeed | 0.20.0 | Apache-2.0 |
| trifast | github.com/latkins/trifast | 0.1.13 | MIT |
| OpenFold3 Triton Evoformer attention | github.com/aqlaboratory/openfold-3 | git 4b59bbf3 | Apache-2.0 |
| MegaFold EvoAttention and fused transition | github.com/Supercomputing-System-AI-Lab/MegaFold | git 845905e7 | MIT |
| geometric-nn-ops (triangle attention and multiplication) | github.com/ROCm/geometric-nn-ops | 1.0.0 (git c58e24cd) | Apache-2.0 |
| NVIDIA BioNeMo Inference Runtime | github.com/NVIDIA-BioNeMo/BioNeMo-Inference-Runtime | 0.2.2 | Apache-2.0 |
| TurboPairFormer | github.com/RyanAIResearch/openfold3_triangle_kernel | 0.1.3.post1 | Apache-2.0 |
| fast_trimul | github.com/tiagomonteiro0715/fast_trimul | 3.0.6 | Apache-2.0 |
| GPU MODE triangle-multiplication kernels | github.com/arseniivanov/trimul | git 558b9f26 | MIT |
| Ligo Biosciences MSA pair-weighted averaging | github.com/Ligo-Biosciences/AlphaFold3 | git 621531e4 (accumulators zero-initialized) | Apache-2.0 |

**Supplementary Table 7. Integrated models against released implementations.** Checks used 5I28 without and with a shared MSA, 3PTB (protein, ligand and calcium) and 1A1K (protein, DNA and zinc). OpenDDE was evaluated on 5I28 only. Each side used three seeds, five samples per seed, no templates and four trunk passes (three for Chai-1). The structural criterion allows the release-to-release mean RMSD plus the larger of 0.5 Å and half of that mean. Brackets give the pLDDT tolerance. Greater dispersion between release samples makes the structural criterion less discriminating. AlphaFold3 used DeepMind weights with the unmodified AlphaFold3 code in the kit. The last column gives the verdicts of the structural and the pLDDT criterion.

| Target | MSA | Model | pLDDT, release / FoldJet (tolerance) | RMSD to release, Å (release variation) | Ligand and ion placement, Å (release variation) | Structure / pLDDT |
| --- | --- | --- | ---: | ---: | ---: | :---: |
| 5I28 | none | AlphaFold3 | 64.98 / 64.31 (2.0) | 1.81 (1.91) | – | pass/pass |
| 3PTB | none | AlphaFold3 | 31.87 / 31.89 (2.0) | 15.47 (15.54) | 12.47 (12.64) | pass/pass |
| 1A1K | none | AlphaFold3 | 95.26 / 95.15 (2.0) | 0.70 (0.67) | 0.26 (0.27) | pass/pass |
| 5I28 | shared | AlphaFold3 | 96.11 / 96.11 (2.0) | 0.20 (0.24) | – | pass/pass |
| 5I28 | none | Boltz-2 | 66.03 / 67.55 (2.0) | 2.73 (2.76) | – | pass/pass |
| 5I28 | none | Chai-1 | 95.09 / 95.02 (2.0) | 0.34 (0.33) | – | pass/pass |
| 5I28 | none | Protenix v1 | 71.76 / 70.46 (6.7) | 1.81 (1.78) | – | pass/pass |
| 5I28 | none | Protenix v2 | 66.74 / 61.61 (11.9) | 3.96 (3.77) | – | pass/pass |
| 5I28 | none | OpenFold3 | 66.17 / 67.82 (2.0) | 2.73 (2.24) | – | pass/pass |
| 5I28 | none | OpenFold3 preview 2 | 53.56 / 50.91 (4.5) | 3.09 (2.16) | – | pass/pass |
| 5I28 | none | RoseTTAFold3 | 73.72 / 72.89 (2.3) | 3.04 (3.15) | – | pass/pass |
| 5I28 | none | IntelliFold2 | 60.22 / 60.53 (2.0) | 2.98 (3.10) | – | pass/pass |
| 5I28 | none | OpenDDE | 71.13 / 68.37 (2.0) | 1.81 (1.47) | – | pass/fail |
| 5I28 | none | ESMFold2 | 92.52 / 92.53 (2.0) | 0.24 (0.29) | – | pass/pass |
| 3PTB | none | Boltz-2 | 98.82 / 98.83 (2.0) | 0.07 (0.08) | 0.07 (0.07) | pass/pass |
| 3PTB | none | Chai-1 | 98.06 / 98.08 (2.0) | 0.12 (0.10) | 0.14 (0.11) | pass/pass |
| 3PTB | none | Protenix v1 | 34.26 / 33.88 (2.0) | 9.68 (9.69) | 12.80 (11.72) | pass/pass |
| 3PTB | none | Protenix v2 | 37.68 / 37.67 (2.0) | 13.69 (13.79) | 17.80 (18.09) | pass/pass |
| 3PTB | none | OpenFold3 | 34.65 / 35.10 (2.4) | 14.61 (13.06) | 20.58 (15.81) | pass/pass |
| 3PTB | none | OpenFold3 preview 2 | 29.69 / 29.85 (2.0) | 16.63 (14.86) | 17.77 (16.34) | pass/pass |
| 3PTB | none | RoseTTAFold3 | 70.06 / 70.09 (2.0) | 15.07 (15.46) | 18.69 (19.85) | pass/pass |
| 3PTB | none | IntelliFold2 | 31.18 / 31.84 (2.0) | 12.03 (11.54) | 14.08 (12.41) | pass/pass |
| 3PTB | none | ESMFold2 | 98.15 / 98.20 (2.0) | 0.06 (0.06) | 0.05 (0.05) | pass/pass |
| 1A1K | none | Boltz-2 | 97.43 / 97.39 (2.0) | 0.46 (0.45) | 0.20 (0.18) | pass/pass |
| 1A1K | none | Chai-1 | 95.59 / 95.90 (2.0) | 0.53 (0.43) | 0.25 (0.20) | pass/pass |
| 1A1K | none | Protenix v1 | 74.93 / 81.40 (8.6) | 12.75 (11.85) | 7.70 (6.95) | pass/pass |
| 1A1K | none | Protenix v2 | 81.74 / 80.26 (2.5) | 8.15 (7.36) | 5.06 (4.64) | pass/pass |
| 1A1K | none | OpenFold3 | 77.60 / 77.55 (2.0) | 0.66 (0.51) | 0.39 (0.34) | pass/pass |
| 1A1K | none | OpenFold3 preview 2 | 86.22 / 86.45 (2.0) | 0.90 (0.76) | 0.44 (0.35) | pass/pass |

| Target | MSA | Model | pLDDT, release / FoldJet (tolerance) | RMSD to release, Å (release variation) | Ligand and ion placement, Å (release variation) | Structure / pLDDT |
|---|---|---|---:|---:|---:|:---:|
| 1A1K | none | RoseTTAFold3 | 84.64 / 84.57 (2.0) | 0.57 (0.63) | 0.23 (0.24) | pass/pass |
| 1A1K | none | IntelliFold2 | 84.82 / 84.94 (2.0) | 1.15 (1.17) | 0.65 (0.70) | pass/pass |
| 1A1K | none | ESMFold2 | 94.38 / 94.40 (2.0) | 0.96 (0.92) | 0.37 (0.34) | pass/pass |
| 5I28 | shared | Boltz-2 | 96.99 / 96.96 (2.0) | 0.54 (0.55) | – | pass/pass |
| 5I28 | shared | Chai-1 | 95.69 / 95.44 (2.0) | 0.41 (0.40) | – | pass/pass |
| 5I28 | shared | Protenix v1 | 96.23 / 96.23 (2.0) | 0.40 (0.38) | – | pass/pass |
| 5I28 | shared | Protenix v2 | 95.85 / 95.82 (2.0) | 0.22 (0.26) | – | pass/pass |
| 5I28 | shared | OpenFold3 | 94.92 / 95.04 (2.0) | 0.28 (0.32) | – | pass/pass |
| 5I28 | shared | OpenFold3 preview 2 | 85.37 / 85.10 (2.0) | 0.10 (0.09) | – | pass/pass |
| 5I28 | shared | RoseTTAFold3 | 86.78 / 86.63 (2.0) | 0.17 (0.20) | – | pass/pass |
| 5I28 | shared | IntelliFold2 | 94.56 / 94.57 (2.0) | 0.10 (0.09) | – | pass/pass |
| 5I28 | shared | OpenDDE | 96.04 / 94.68 (2.0) | 0.17 (0.09) | – | pass/pass |
| 5I28 | shared | ESMFold2 | 94.07 / 92.54 (2.0) | 0.16 (0.14) | – | pass/pass |

**Supplementary Table 8. Accuracy of every backend against the float64 result.** Number of test cases per GPU in each accuracy grade. A case is accurate if its worst error lies within the larger of the error of the PyTorch reference and a fixed tolerance. It is medium within five times that bound and low beyond it as described in Supplementary Note 3. PyTorch is accurate in nearly every case because its own error sets the bound. Each backend covers different operation types, modes and precisions. Its shares therefore come from a different set of cases and are not directly comparable between backends. On the H100 72% of the CUDA cases are accurate and 28% are medium. Two of the four low cases are float32 gradients of the smooth-lDDT loss at 5,120 and 7,168 atoms with a relative error of $1.2–1.3 \times 10^{-3}$ in the CUDA and Triton kernels alike. The other two are LayerNorm-bias gradients of RoseTTAFold3 that are close to zero, where a relative error is not meaningful.

| GPU | Backend | Cases measured | Accurate | Medium | Low |
| --- | --- | ---: | ---: | ---: | ---: |
| H100 | FoldJet Engine CUDA | 3,946 | 2,833 (72%) | 1,109 (28%) | 4 |
| H100 | FoldJet Engine Triton | 3,944 | 2,848 (72%) | 1,092 (28%) | 4 |
| H100 | PyTorch (bf16/TF32) | 7,926 | 7,864 (99%) | 62 (1%) | 0 |
| H100 | Anthropic kernels | 1,882 | 1,517 (81%) | 344 (18%) | 21 |
| H100 | cuEquivariance | 1,875 | 1,487 (79%) | 388 (21%) | 0 |
| A100 | FoldJet Engine CUDA | 3,969 | 2,827 (71%) | 1,140 (29%) | 2 |
| A100 | FoldJet Engine Triton | 3,959 | 2,829 (71%) | 1,128 (28%) | 2 |
| A100 | PyTorch (bf16/TF32) | 7,929 | 7,878 (99%) | 51 (1%) | 0 |
| A100 | Anthropic kernels | 2,136 | 1,790 (84%) | 333 (16%) | 13 |
| A100 | cuEquivariance | 1,882 | 1,451 (77%) | 431 (23%) | 0 |
| RTX 5090 | FoldJet Engine CUDA | 3,738 | 2,679 (72%) | 1,057 (28%) | 2 |
| RTX 5090 | FoldJet Engine Triton | 3,726 | 2,639 (71%) | 1,085 (29%) | 2 |
| RTX 5090 | PyTorch (bf16/TF32) | 7,473 | 7,426 (99%) | 47 (1%) | 0 |
| RTX 5090 | Anthropic kernels | 1,882 | 1,562 (83%) | 294 (16%) | 26 |
| RTX 5090 | cuEquivariance | 1,740 | 1,337 (77%) | 403 (23%) | 0 |
| B200 | FoldJet Engine CUDA | 3,986 | 2,977 (75%) | 1,007 (25%) | 2 |
| B200 | FoldJet Engine Triton | 4,024 | 2,956 (73%) | 1,066 (26%) | 2 |
| B200 | PyTorch (bf16/TF32) | 8,076 | 8,018 (99%) | 58 (1%) | 0 |
| B200 | Anthropic kernels | 2,212 | 1,915 (87%) | 281 (13%) | 16 |
| B200 | cuEquivariance | 1,924 | 1,520 (79%) | 404 (21%) | 0 |

**Supplementary Table 9. Medians over sample pairs.** Median differences between the samples of each kernel backend and the PyTorch samples that start from the same noise and between different PyTorch samples. Anthropic's kernels come from a separate run (Methods).

| Backend | Sample pairs | RMSD median (Å) | RMSD 90th pct. (Å) | abs ΔpLDDT median | abs ΔPAE median (Å) |
| --- | ---: | ---: | ---: | ---: | ---: |
| FoldJet Engine kernels | 1,225 | 0.34 | 3.00 | 0.21 | 0.12 |
| FoldJet Engine FP8 | 1,225 | 0.49 | 4.37 | 0.44 | 0.25 |
| Anthropic kernels | 1,155 | 0.32 | 2.67 | 0.20 | 0.11 |
| PyTorch vs PyTorch, different samples | 2,450 | 1.47 | 16.25 | 0.37 | 0.30 |

**Supplementary Table 10. Scores against the experimental structures.** Five-sample mean scores with each kernel backend and with the PyTorch backend. The table gives the mean over targets and the median absolute and mean signed differences. It also gives the share of targets whose difference lies within one standard deviation of the five PyTorch samples.

| Score | Backend | n | PyTorch | FoldJet | Median abs. Δ | Mean Δ | Within 1 s.d. |
| --- | --- | ---: | ---: | ---: | ---: | ---: | ---: |
| Monomers, lDDT | FoldJet Engine kernels | 98 | 0.730 | 0.732 | 0.0039 | +0.0021 | 87% |
| Monomers, lDDT | FoldJet Engine FP8 | 98 | 0.730 | 0.719 | 0.0080 | −0.0108 | 73% |
| Interfaces, DockQ | FoldJet Engine kernels | 124 | 0.502 | 0.508 | 0.0030 | +0.0063 | 93% |
| Interfaces, DockQ | FoldJet Engine FP8 | 124 | 0.502 | 0.506 | 0.0036 | +0.0045 | 90% |
| Protein–ligand, lDDT-PLI | FoldJet Engine kernels | 39 | 0.789 | 0.792 | 0.0068 | +0.0033 | 95% |
| Protein–ligand, lDDT-PLI | FoldJet Engine FP8 | 39 | 0.789 | 0.793 | 0.0053 | +0.0045 | 87% |

**Supplementary Table 11. Top-ranked FoldBench scores relative to the Anthropic kit.** Scores are success rates (%) for interfaces and mean lDDT (0–100) for monomers. Differences are paired by target. The first 95% interval resamples targets; the second also resamples seeds. The final column gives the standard deviation of kit top-ranked scores across five seeds. Interface tasks count interfaces and monomer tasks count targets. FoldJet used the confidence-head score alone for 8g88 (Supplementary Note 3).

| Task | Evaluations | Anthropic kit | bf16 | Δ bf16 (95% interval; with seeds) | FP8 | Δ FP8 (95% interval; with seeds) | Kit s.d. between seeds |
| --- | --- | --- | --- | --- | --- | --- | --- |
| Antibody–antigen | 166 | 47.6 | 48.8 | +1.2 (-3.0 to +5.4; -4.2 to +5.4) | 45.8 | -1.8 (-6.0 to +2.4; -6.6 to +3.0) | 2.2 |
| Protein–protein | 277 | 72.6 | 71.5 | -1.1 (-3.6 to +1.4; -3.2 to +1.8) | 72.9 | +0.4 (-2.2 to +2.9; -2.5 to +2.9) | 1.7 |
| Protein–peptide | 47 | 83.0 | 85.1 | +2.1 (-4.3 to +8.5; -4.3 to +10.6) | 83.0 | +0.0 (-6.4 to +6.4; -4.3 to +8.5) | 2.8 |
| Protein–ligand | 540 | 63.7 | 64.6 | +0.9 (-0.9 to +2.8; -1.5 to +2.6) | 63.7 | +0.0 (-1.9 to +1.9; -2.0 to +2.0) | 0.9 |
| Protein–DNA | 319 | 77.4 | 77.1 | -0.3 (-2.8 to +2.2; -2.2 to +3.1) | 78.1 | +0.6 (-1.6 to +2.8; -2.2 to +2.8) | 1.5 |
| Protein–RNA | 70 | 67.1 | 65.7 | -1.4 (-7.1 to +2.9; -5.7 to +2.9) | 61.4 | -5.7 (-11.4 to -1.4; -8.6 to +1.4) | 1.2 |
| Monomer protein | 334 | 88.4 | 88.2 | -0.1 (-0.3 to +0.1; -0.3 to +0.1) | 88.4 | +0.1 (-0.2 to +0.4; -0.2 to +0.3) | 0.1 |
| Monomer RNA | 15 | 63.9 | 60.7 | -3.2 (-5.7 to -1.0; -4.9 to +1.5) | 58.0 | -5.9 (-10.0 to -2.7; -7.9 to -0.7) | 1.5 |
| Monomer DNA | 14 | 46.4 | 49.0 | +2.6 (-0.2 to +5.3; -1.3 to +5.1) | 46.5 | +0.0 (-2.8 to +3.0; -2.9 to +3.6) | 2.2 |

**Supplementary Table 12. RNA monomers with the same seeds in every backend.** AlphaFold3 on the 15 RNA monomers of FoldBench with the Anthropic kit, the PyTorch backend of FoldJet and FoldJet with its bf16 and FP8 kernels. Every backend used the seeds 42, 66, 101, 2024 and 8888 with five samples each. The top−1 sample is picked by the ranking score as in FoldBench, and the mean covers all 25 samples. Scores are lDDT times 100, and differences come with 95% paired bootstrap intervals over the targets. Within a target the ranking scores do not follow lDDT. Their median Spearman correlation over the 25 samples is −0.06 for the kit and 0.14 for FoldJet bf16 on RNA monomers and −0.04 and −0.02 on DNA monomers. The top−1 sample of the kit lies 3.2 points above its mean on RNA monomers and 2.9 points below on DNA monomers (Supplementary Note 3).

| Score | Anthropic kit | PyTorch backend | FoldJet bf16 | FoldJet FP8 | bf16 − PyTorch | PyTorch − kit | bf16 − kit | FP8 − PyTorch |
| --- | --- | --- | --- | --- | --- | --- | --- | --- |
| Top-1 sample | 63.9 | 59.0 | 60.7 | 58.0 | +1.7 (-1.4 to +6.0) | -4.9 (-8.8 to -1.7) | -3.2 (-5.7 to -1.0) | -0.9 (-3.3 to +1.5) |
| Mean of 25 samples | 60.7 | 60.5 | 60.8 | 59.1 | +0.3 (-0.7 to +1.0) | -0.2 (-1.2 to +0.8) | +0.0 (-1.0 to +1.1) | -1.4 (-3.0 to -0.2) |

### Supplementary Data

**Supplementary Data 1. Comparative performance benchmarks across public kernel implementations.** Per-call execution latencies for FoldJet Engine alongside the fastest alternative across each evaluated GPU architecture, operation type, precision regime, execution mode, and sequence scale. Benchmark evaluations encompass token lengths of 512, 1,024, and 2,048 on NVIDIA H100, A100, RTX 5090, and B200 architectures. Training latencies reflect unified forward and backward pass execution. The best_candidate column specifies the fastest alternative implementation for each benchmark context, including cuEquivariance where applicable. Runtimes are denoted in milliseconds, with ratio indicating the execution latency of the baseline divided by that of FoldJet Engine; >1 means FoldJet Engine is faster. The basis column indicates the profiling mode, reflecting CUDA graph execution across all entries. The engine_status column classifies execution outcomes into successful measurements (ok), unsupported functional configurations (unsupported), and memory-constrained exclusions (skipped). Execution metrics and ratios are omitted when runs could not be completed.

**Supplementary Data 2. Whole-model inference latency profiles across the 27-target FoldBench evaluation panel.** Eager-mode warm inference execution latencies comparing FoldJet Engine’s native bf16 kernels against the reference PyTorch backend across the 27 FoldBench target assemblies. Each entry delineates the target GPU architecture, model series, target assembly, FoldBench domain category, and input sequence scale in tokens. The engine_s and torch_s columns report execution times in seconds under eager evaluation, omitting torch.compile compilation and CUDA graph capture overheads. Complete evaluations cover 11 models on H100 and A100 and 9 models on the RTX 5090 architecture (ESMFold2 and OpenFold3 preview 2 were excluded on RTX 5090). Omitted timing entries denote evaluation attempts that failed to complete, mostly PyTorch runs that ran out of memory.

**Supplementary Data 3. Operation-level paired execution speed-up metrics.** Pairwise execution latency comparisons evaluating FoldJet Engine CUDA kernels against PyTorch, FoldJet Engine Triton kernels, Anthropic kernels, and cuEquivariance implementations. Each record summarizes evaluations for a specified GPU architecture, operation type, execution mode, and reference baseline across strictly paired benchmark configurations completed by both frameworks. Training evaluations include both forward and backward passes. For each paired evaluation, the speed-up ratio is computed as the reference runtime divided by the FoldJet Engine CUDA runtime, where values greater than unity denote performance advantages for FoldJet Engine. The cases column enumerates strictly paired test instances, while geomean_ratio, min, and max represent the geometric mean, minimum, and maximum speed-up factors, respectively. The cases_cuda_faster column counts configurations in which FoldJet Engine CUDA kernels demonstrated superior throughput. Evaluated sample spaces vary depending on baseline kernel coverage.

**Supplementary Data 4. Sample-averaged structural prediction accuracy metrics.** Structural validation scores quantified against experimental reference structures for predictions generated across the 27-target FoldBench evaluation panel. Each record specifies the target model, FoldBench domain task, and evaluated structural entity (monomer, interface, or ligand). Accuracy metrics comprise lDDT for monomeric targets, DockQ for interchain interfaces, and lDDT-PLI for protein–ligand complexes. The key column delineates the assembly identifier and associated molecular entities. The engine, engine_fp8, and torch columns denote unranked mean scores computed across five samples of each target under default FoldJet Engine bf16 precision, optional FP8 precision, and the PyTorch backend, respectively. The torch_sd column indicates the empirical standard deviation across the five reference PyTorch predictions. Empty entries correspond to uncomputed structural metrics and are excluded from comparative statistical summaries.
